# Magnetic actuation drives cartilage tissue maturation and assembly

**DOI:** 10.64898/2026.12.27.776995

**Authors:** Noam Demri, Sara Grasselli, Carolina Rodrigues, Alba Pueyo Moliner, Simone Schürle, Jos Malda

## Abstract

Despite significant advances in tissue engineering, recreating native cartilage *in vitro* remains challenging, largely due to an incomplete understanding of how mechanical cues regulate tissue development. Here, we investigated the role of mechanical stimulation in cartilage formation using magnetic bioreactors designed to actuate magnetically labeled cartilage microtissues. Equine articular cartilage progenitor cells were labeled with iron oxide nanoparticles, enabling magnetic responsiveness. Cells were assembled into spheroids and cultured under static compression, dynamic compression, and dynamic sliding using automatically actuated magnets. Dynamic stimulation applied from day 14 enhanced tissue mechanical properties and increased glycosaminoglycan and collagen deposition. Earlier stimulation, initiated from day 1, resulted in greater effects, generating larger tissues with higher glycosaminoglycan content under both static and dynamic loading conditions, including without TGF-β supplementation. Beyond enhancing matrix production, magnetic actuation promoted the fusion and assembly of multiple spheroids into larger constructs, led to enhanced tissue stiffness and collagen organization resembling the arch-like architecture of native articular cartilage. Together, these findings demonstrate that dynamic, multidirectional mechanical stimulation substantially enhances chondrogenesis and underscores the importance of stimulation timing during tissue development. Furthermore, they establish magnetic actuation as a versatile platform for both mechanical conditioning and biofabrication of engineered cartilage.

## I. Introduction

Several hundred million people suffer from articular cartilage defects and osteoarthritis worldwide^1^. With an aging population, the need for effective hyaline articular cartilage repair continues to grow. Yet this remains a major challenge due to cartilage’s limited regenerative capacity^2^. The difficulty lies in the exceptionally slow turnover of extracellular matrix in avascular cartilage tissue^3^.

Nonetheless, new strategies to replace or regenerate cartilage are emerging, such as microfracture, autologous chondrocyte implantation, and autografts^4^. The development of implantable, engineered cartilage constructs has recently emerged as a promising approach. *In vitro* cartilage production enables precise control of the cartilage microenvironment, notably the cellular and matrix composition^5–7^. The mechanical properties of the tissues can also be modulated. Cell-laden hydrogels could notably be reinforced by melt electrowritten scaffolds^8^, which preserved their structural integrity, mechanical properties and displayed good integration even after 6 months of implantation in equine *in vivo* models^9^.

Despite these advances in cartilage repair strategies, the precise recapitulation of native cartilage has yet to be fully realized, largely due to an incomplete understanding of the mechanisms governing the formation of its unique architecture. Indeed, articular cartilage is constituted of a very dense matrix with a low cell density^10^. This matrix is characterized by a network of hydrated proteoglycans and collagen type II fibers that display a progressive, depth-dependent change in orientation, from parallel to the surface to perpendicular in the deep zone closer to the bone^11,12^. This arch-like pattern is directly related to the mechanical function of cartilage, as it enables the tissue to better withstand the complex compressive and shear stresses present in the joint^13^. Therefore, investigating how this architecture is formed and responds to mechanical stresses, could not only enable the engineering of more physiologically relevant cartilage tissues, but also overall advance cartilage repair strategies.

The role of several factors in the formation of cartilage anisotropic structure has been investigated to date, both using anisotropic materials or replicating post-natal development. For instance, geometrical cues have notably proved capable of directing both cellular and collagen alignment in melt-electrofibrillated scaffolds^14^. While it has been established for several decades that chemical factors induce overall matrix production and differentiation^15^, directional chemical cues have more recently been shown to further improve matrix organization^16^. As cartilage is under constant loading *in vivo*, it has also become apparent that dynamic mechanical stimulation also enhances matrix production and tissue maturation^17,18^. These observations have often leveraged bioreactors capable of applying mechanical forces to tissues *in vitro*. Nonetheless, these systems usually require direct contact with tissues they stimulate, making them technically demanding, especially in the case of dynamic stimulation under sterile conditions, therefore limiting scalability and the range of forces that can be applied.

The need for remote actuation and manipulation of *in vitro* tissues has led to the emergence of contact-free tissue engineering approaches, particularly magnetic-driven strategies^19,20^. Magnetic forces can be applied to scaffolds^21–23^ or directly to cells that have been labeled with iron oxide nanoparticles^13,24–26^, enabling multiple tissue engineering applications, from controlling cellular organization to magnetic bioprinting, and the assembly of biological units. The contact-free nature of magnetism also offers a wide range of ways to stimulate magnetic tissues, with actuation capabilities and scales that are often difficult to achieve using conventional approaches^13^.

In this study, we present the development of multiple magnetic bioreactors capable of actuating tissues made from magnetically labeled articular cartilage progenitor cells (ACPCs). We show the induction of static and dynamic compression, as well as dynamic sliding, of cartilage spheroids in parallel, in 48-well plates. We further demonstrate the positive impact of mechanical stimulation on cartilage formation and highlight the key effect of stimulation timing. While stimulation at later timepoints proved to be most effective under dynamic forces combining compression and shear, early stimulation had the greatest impact, even under static compression. Moreover, we prove that magnetic actuation systems can be leveraged to assemble spheroids of various scales, improving fusion under dynamic stimulation and generating large-scale tissues with collagen arch-like patterns that resemble those observed in native cartilage.

## II. Results

### a. Optimizing the magnetic labeling of cartilage microtissues

Articular cartilage progenitor cells (ACPCs) were magnetically labeled with a solution of iron oxide nanoparticles, enabling nanoparticles endocytosis, and making cells magnetically responsive^24,27^. Cells from two sources were magnetically labeled: immature (foal) equine ACPCs, which were used to optimize the magnetization and actuation of cartilage tissues, and ACPCs derived from an adult horse, meant to confirm the efficacy of the approach using a cell source with a lower chondrogenic capacity.

The amount of iron internalized by the cells was assessed via a magnetophoresis system^28^ (Supplementary Figure 1). In the case of foal ACPCs, a first incubation protocol of 2mM [Fe] for 30 min led to 3 pg of internalized iron per cell (Figure 1A) without impacting viability (Figure 1B-C). Increasing the iron concentration to 16 mM [Fe] only resulted in a 3-fold increase in iron uptake, likely indicating saturation of the cellular endocytic capacity, and negatively impacted cell viability.

**Figure 1.**
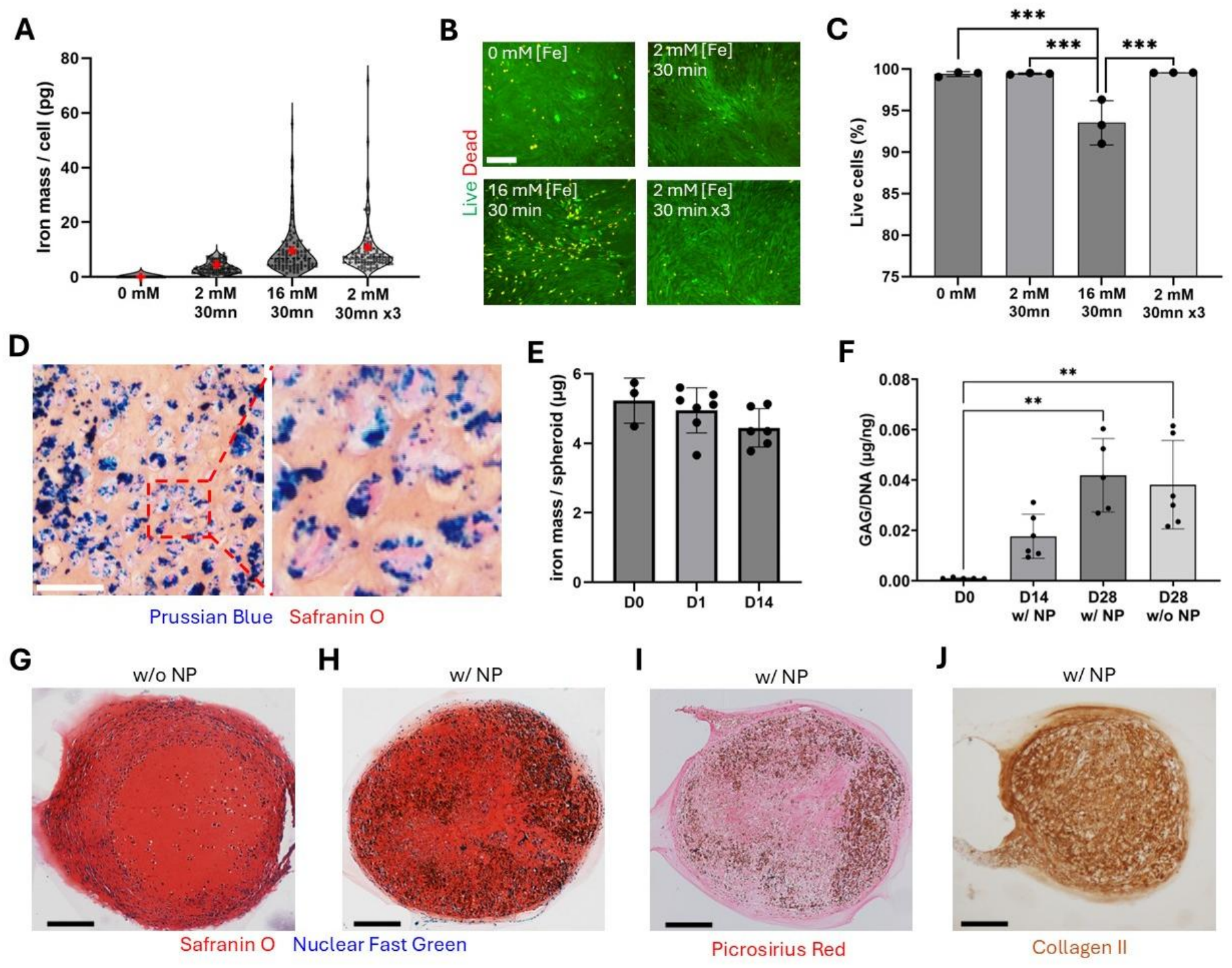
Viable magnetization of cartilage cells and evaluation of the chondrogenic phenotype. (A) Amount of iron internalized by foal articular cartilage progenitor cells (ACPCs) following different magnetic labeling protocols (Control, 2 mM [Fe] for 30 min, 16 mM [Fe] for 30 min, and 2 mM [Fe] for 30 min once daily for 3 consecutive days). (B) Representative images and (C) quantification of Live/Dead staining of cartilage cells immediately after magnetic labeling (scale bar = 200 µm). (D) Perl’s Prussian blue staining for iron in a 14-day-old ACPCs spheroid subjected to sequential magnetic labeling, counterstained with Safranin O (scale bar = 50 µm). (E) Amount of magnetic iron retained in spheroids formed from 5 × 10^5^ magnetically labeled foal ACPCs at days 0, 1 and 14. (F) GAG/DNA content of spheroids cultured with and without magnetic labeling after 1, 14 and 28 days of chondrogenic differentiation. Safranin O staining for GAGs, counterstained with Nuclear Fast green, in (G) an unlabeled and (H) a magnetically labeled foal cells spheroid at day 28. (I) Picrosirius red staining and (J) collagen type II immunostaining of a magnetically labeled foal cells spheroid at day 28 (scale bars = 200 µm).

To prevent cell death a sequential labeling strategy was adopted^24^. Foal ACPCs were incubated with lower iron concentrations (2 mM) for 30 min, once a day over three consecutive days, leading to an average uptake of 10 pg of iron per cell, this time without compromising cell viability. In the case of adult ACPCs, the same protocol enabled the internalization of an average 13 pg of iron per cell (Supplementary Figure 2).

Therefore, this sequential labeling was consistently applied to both cell types throughout the rest of this study. To further confirm the potential of this magnetic labeling for cartilage tissue engineering, the magnetically labeled foal ACPCs were compacted to form 5 × 10^5^-cell spheroids and then placed in chondrogenic differentiation medium. Perls’ Prussian blue staining (Figure 1D) highlighted that iron remained present in the spheroids, even after two weeks. Magnetophoresis on whole spheroids confirmed the presence of approximately 5 µg of iron per spheroid on average (Figure 1E), consistent with the individual cell measurements, with only a non-significant decrease over time.

To assess that the iron remaining in the tissues did not impair chondrogenesis, the content in glycosaminoglycans (GAGs), key matrix components produced by maturing chondrocytes, was assessed relative to DNA content over time. This showed a steady increase over a month of differentiation, without significantly diverging from values observed in non-magnetically labeled spheroids (Figure 1F), which was further supported by Safranin O staining (Figure 1G-H). Moreover, the overall presence of collagen throughout magnetically labeled tissues was confirmed (Figure 1I), especially collagen type II (Figure 1J), which is specific to hyaline cartilage differentiation.

This first step of optimization confirmed that ACPCs can be incubated with magnetic nanoparticles without undermining viability or chondrogenic potential, enabling further magnetic actuation of magnetized cartilage tissues.

### b. Magnetic stimulation of cartilage microtissues

Placing a magnet below a magnetically labeled spheroid could induce compression, and therefore mimic compressive forces present *in vivo* (Figure 2A). A 6 x 6 mm cylindrical N45 magnet was selected to achieve such stimulation, as a good compromise between locally strong magnetic forces and a small size (Figure 2B). The closer the magnet, the higher the magnetic field (Figure 2C) and gradient (Figure 2D) were. In the case of a 1 mm magnetic spheroid loaded with 5 µg of iron, modeled as a single point, this resulted in a force following an exponential curve until reaching a plateau at approximately 80 µN (Figure 2E).

**Figure 2.**
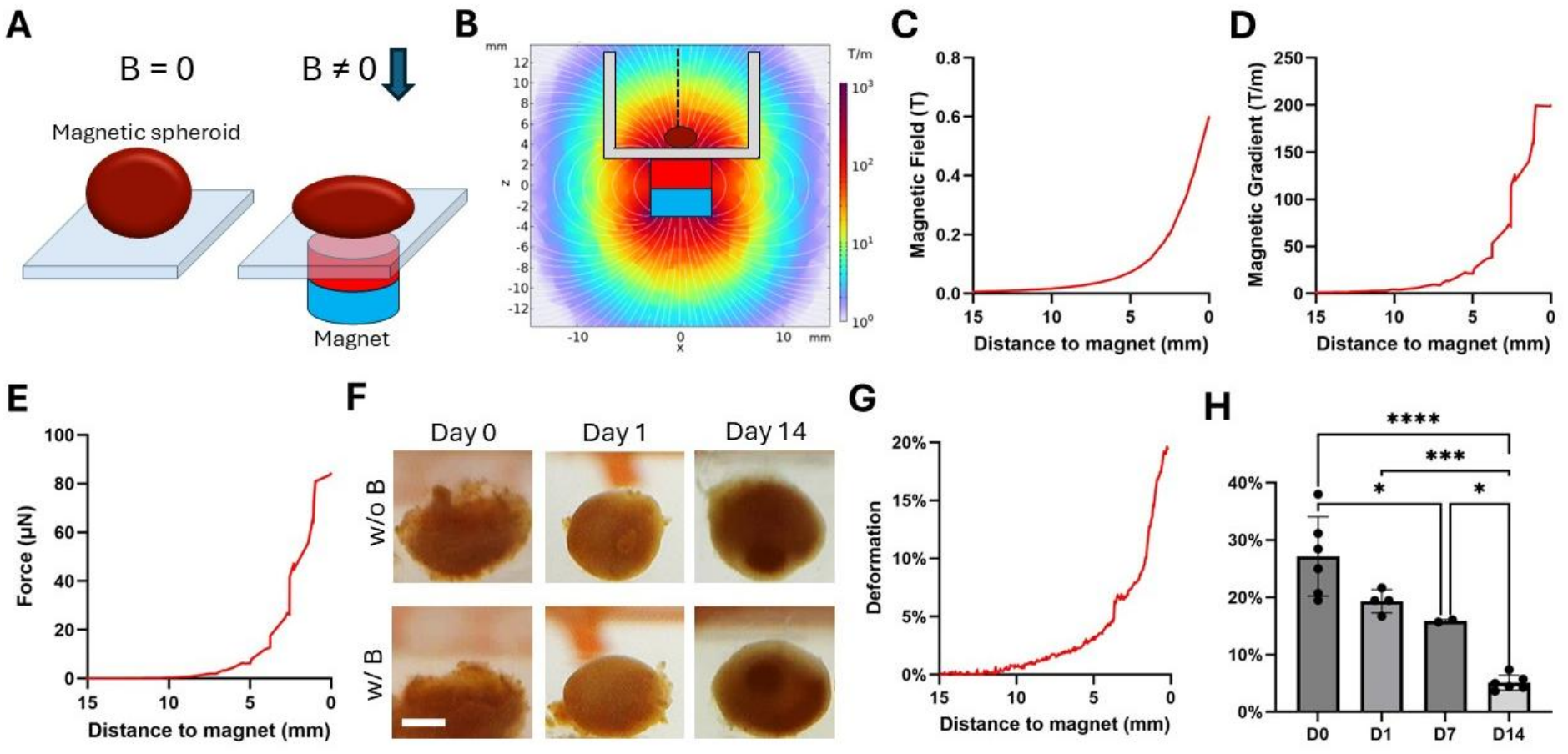
Magnetic compression of cartilage microtissues. (A) Schematic illustration of the compression of a magnetic spheroid using a permanent magnet. (B) Magnetic field gradient and field lines around a permanent magnet positioned below a culture well with a spheroid, generated from COMSOL simulations. COMSOL simulations of (C) the magnetic field, (D) the magnetic field gradient and (E) the compressive force exerted on a spheroid containing 5 µg of magnetic iron, calculated along the central vertical axis extending from one pole of the magnet. (F) Side-view images of magnetically labeled spheroids at days 0, 1 and 14 positioned on a 150-µm-thick glass coverslip before and during the application of a permanent magnet directly below the coverslip (scale bar = 500 µm). (G) Vertical deformation of a spheroid at day 1 as a magnet approaches to within 150 µm of the spheroid. (H) Maximum deformation of spheroids at days 0, 1, 7 and 14 with the magnet positioned 150 µm away from the spheroid.

A system to characterize tissues under compression in close proximity to the magnet was developed, by placing spheroids on top of a 150 µm-thick glass coverslip, with an automatically actuated magnet placed underneath the coverslip, and a camera system imaging the spheroid actuation from the side (Supplementary Figure 3). Approaching the magnet resulted in a clear deformation of the spheroids (Figure 2F-G, Supplementary Movie 1). The maximum deformation was reached when the spheroid was 150 µm away from the magnet, decreasing progressively over time, from 27% to 5% from days 0 to14 respectively (Figure 2H), likely due to their maturation since their magnetic properties remained unchanged during the first weeks of culture (Figure 1E).

This characterization led to the design of a first magnetic bioreactor made of an array of magnets placed directly below a 48-well plate, with a magnet at the center of each well (Supplementary Figure 4A), enabling contact-free parallel stimulation of spheroids in sterile conditions. Considering the 1 mm-thick bottom of the well, the magnetic field and gradient at the center of a 1 mm spheroid would be 325 mT and 138 T/m respectively, resulting in a force of 55 µN. As the magnetic force can be seen as a form of “super-gravity”^29^, this could also be represented as 11 times Earth’s gravitational acceleration on this spheroid.

The initial dynamic system was adapted to move an array of magnets vertically below a multiwell plate (Supplementary Figure 4B). It was programmed to move between 6 and 0 mm away from the bottom of the plate. For a 1 mm spheroid with 5 µg of iron, this resulted in dynamic forces at its center alternating between 2 µN and 55 µN every 3 s (Figure 3A) and deformations between 6.5% and 9% (Figure 3B-C, Supplementary Movie 2). A magnet speed of 2 mm/s was selected to match 1 Hz in frequency, previously suggested to optimize matrix production^17,18^, while considering the motor capabilities.

**Figure 3.**
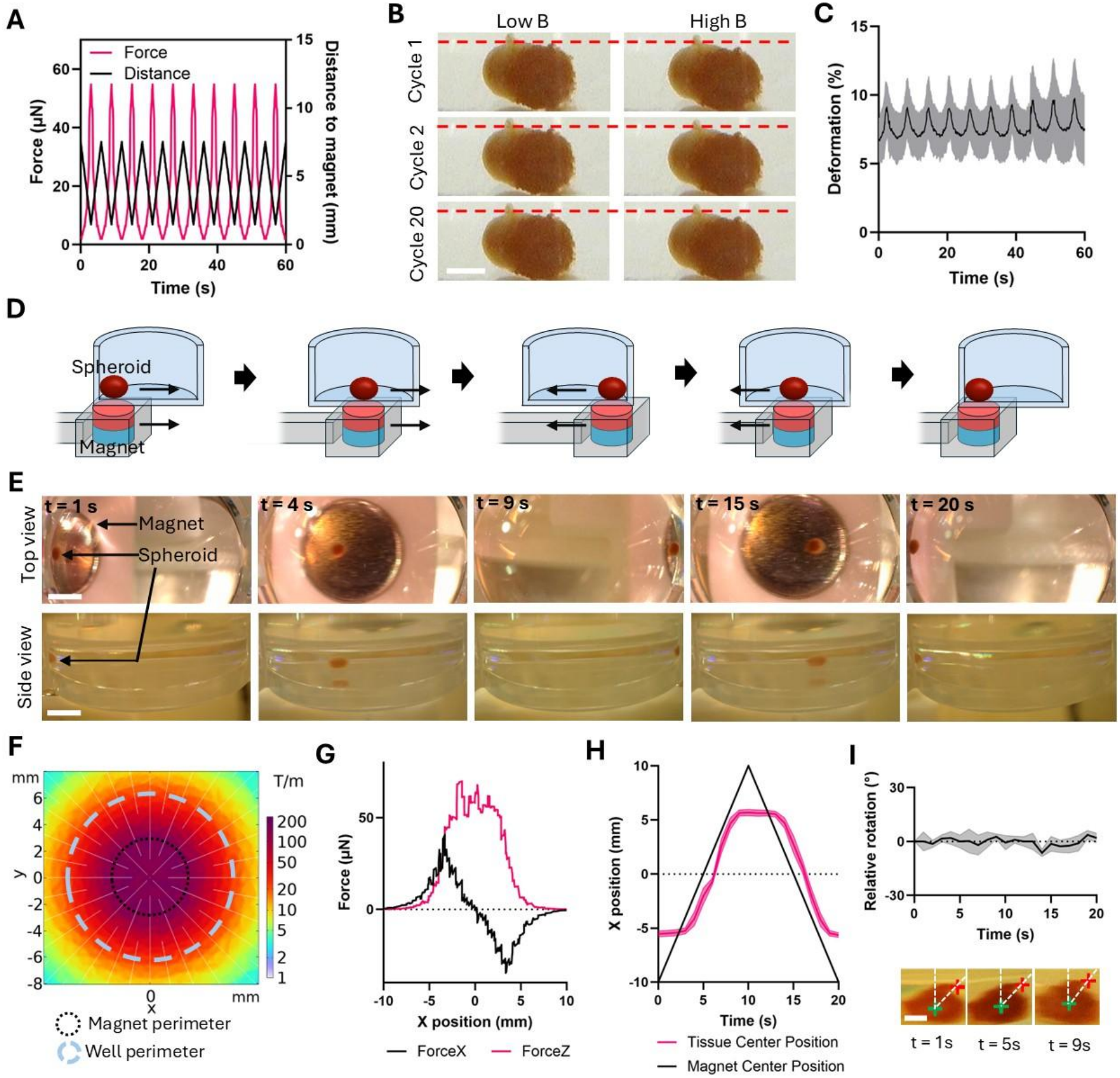
Dynamic magnetic stimulation of microtissues. (A) Variation in the vertical magnetic force exerted at the center of a 1 mm spheroid containing 5 µg of iron in relation to the distance of the magnet to this point, resulting from the cyclical movement of a magnet moving up and down below the spheroid-containing culture well (repeated vertical movements between 0 and 6 mm from the bottom surface of a multi-well plate at a speed of 2 mm/s). (B) Images of a spheroid at day 1 under alternating low and high magnetic loading. Red lines indicate the spheroid boundaries at low magnet loading to facilitate visualization of small deformations (scale bar = 500 µm). (C) Plot of the dynamic vertical deformation of spheroids subjected to cyclical compression over 60s (n=5). (D) Schematic illustrations and (E) top- and side-view images of a magnet positioned directly below a culture well, undergoing automated horizontal actuation and dragging a magnetic spheroid across the bottom of the culture well (scale bar = 2 mm). (F) Magnetic field gradient and field lines in the horizontal XY plane 1.5 mm above a permanent magnet, as generated by COMSOL simulations. (G) Vertical (Z) and horizontal (X) components of the magnetic force as a function of horizontal position (X) relative to the center of the magnet, calculated for a 1 mm spheroid containing 5 µg in a culture well positioned directly above the magnet. (H) Horizontal trajectories (X positions) of the center of the magnet and the center of a spheroid during one cycle of horizontal stimulation (n = 6). (I) Relative rotation of a spheroid during one cycle of horizontal stimulation, determined by tracking the angular displacement of a distinct morphological feature on a spheroid over time, as illustrated in the images below the graph (n = 3; scale bar = 500 µm).

By rotating the orientation of the motors by 90°, a row of magnets could be moved back and forth below the culture plate (Supplementary Figure 4C) along a horizontal trajectory of 20 mm under a well, at a speed of 2 mm/s. A spheroid in the well would be forced to follow the trajectory and dragged across the well (Figure 3D-E, Supplementary Movies 3 and 4), inducing both compression and shear. The magnetic gradient, and therefore the magnetic forces, remained high throughout the well, above 100 T/m in most of the well, and the magnetic field lines would converge towards the center (Figure 3F). For a spheroid loaded with 5 µg of iron, the vertical force would plateau at 55 µN within the perimeter of the magnet while the horizontal forces would reach a maximum peak of approximately 35 µN at the very edge of the magnet (Figure 3G). As the horizontal force changed sign in the center, spheroids were attracted towards it but could not be dragged while remaining in the center. This resulted in a slight delay in the spheroid movement when compared to the magnet (Figure 3H). The maximum distance of 2,5 mm indicated a vertical force of around 50 µN and a horizontal force above 20 µN to move the spheroid. To confirm that this was due to friction, spheroids were filmed from the side, which showed no rotation of the tissue (Figure 3I). The horizontal magnetic force therefore mostly compensates for friction of approximately 20 µN, equivalent to an interfacial shear stress of 25.5 Pa for a 1 mm wide spheroid making full contact with the surface.

### c. Dynamic stimulation from day 14 onwards improves cartilage formation

ACPCs were aggregated after magnetic labeling into 5 × 10^5^-cell spheroids in agarose wells on day 0 and placed in chondrogenic medium. The spheroids were left to mature without stimulation for 1 or 14 days and then stimulated until collection on day 28 (Figure 4A). In addition to an unstimulated control, four different stimulations were considered: static compression, dynamic compression either 1h per day or 24h per day and dynamic sliding 1h per day.

**Figure 4.**
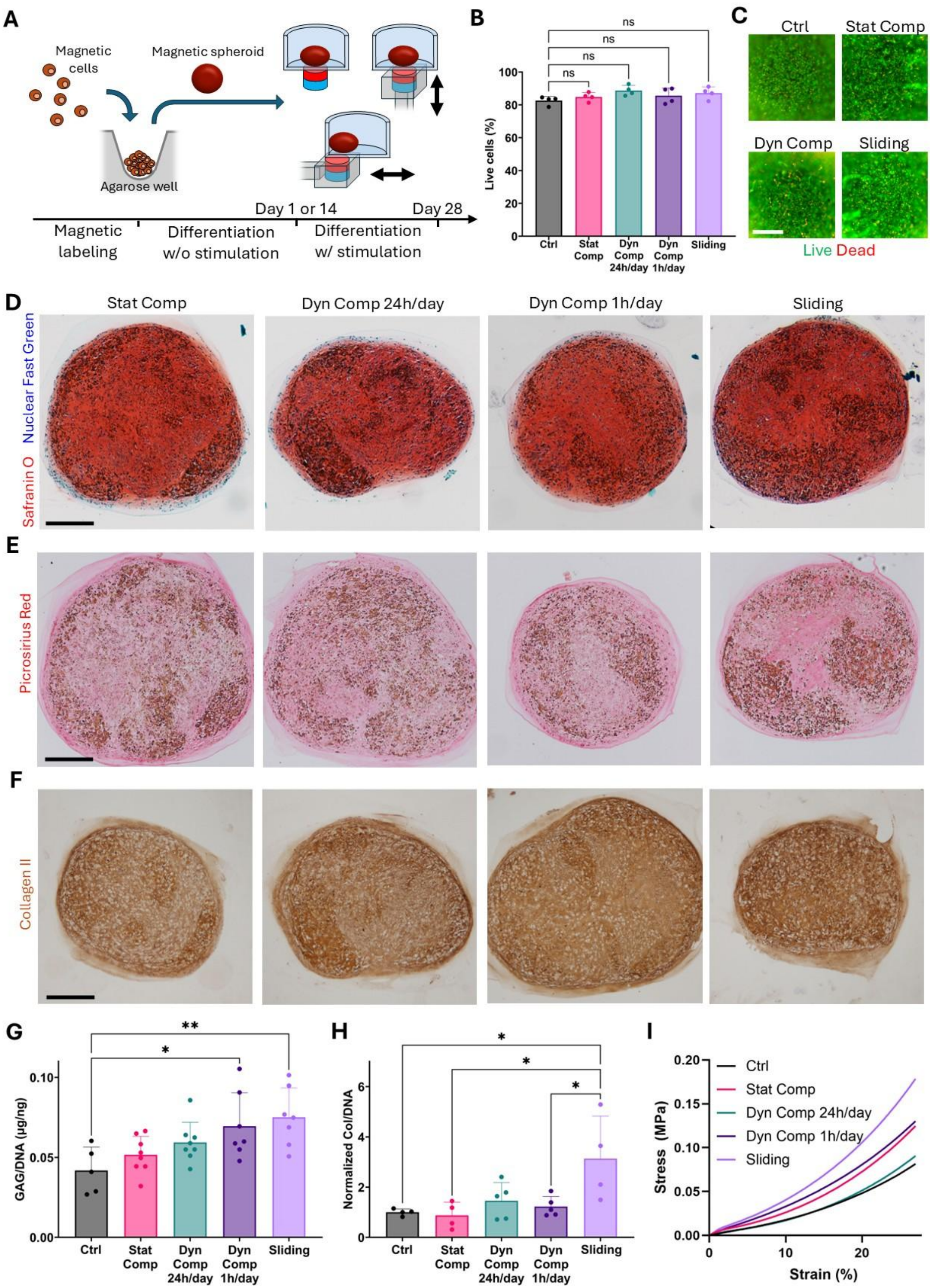
Dynamic magnetic stimulation initiated on day 14 improves chondrogenesis. (A) Schematic overview of the experimental design, including consecutive steps of magnetic labeling, spheroid formation, stimulation with different magnetic bioreactors from days 1 or 14 of differentiation and sample collection on day 28. (B) Quantification and (C) representative images of Live/Dead staining of cartilage spheroids stimulated since day 14 on day 28 (scale bar = 200 µm). (D) Safranin O staining, counterstained with Nuclear Fast Green, (E) Picrosirius Red staining and (F) collagen type II immunostaining of 28-day-old foal ACPC spheroids stimulated from day 14 onwards by static magnetic compression, dynamic magnetic compression, either 1h or 24h per day, and dynamic sliding for 1h per day (scale bar = 200 µm). (G) GAG/DNA content, (H) collagen/DNA content, normalized to the control, and (I) stress-strain curves of 28-day-old foal ACPC spheroids that underwent the different stimulation regimes from day 14 onwards (n = 11 for control, 5 for static compression, 3 and 4 for dynamic compression 24h and 1h per day respectively and 5 for sliding).

Spheroids were initially only stimulated since day 14. Live/Dead staining confirmed viability of the tissues up to approximately 80% across all conditions on day 28 (Figure 4B-C). Histological stainings also showed good chondrogenic differentiation in all conditions, with a strong presence of GAGs (Figure 4D) and collagen (Figure 4E) in the foal tissues after a month of differentiation, notably collagen type II (Figure 4F). This was confirmed by increased GAG/DNA (Figure 4G) and collagen/DNA (Figure 4H) contents in stimulated spheroids, especially under dynamic stimulation, with the highest values reached for the sliding condition. Moreover, mechanical compression testing of foal spheroids revealed improved mechanical properties of the stimulated tissues, the stiffest ones also being those that underwent dynamic sliding (Figure 4I). Although GAG production was lower in spheroids made from adult ACPCs, dynamic stimulation increased the overall amount of GAGs (Supplementary Figure 5). Considering the concordance between biochemical assays and mechanical testing, the improved mechanical behavior is likely due to an enhanced production of GAGs and collagen.

### d. Magnetic assembly of cartilage spheroids

Magnetic bioreactors were then applied to larger cartilage constructs, made by assembling spheroids together, by simply placing a magnet below a group of spheroids present in the same well for 2h on day 14 (Figure 5A). After assembly, the previously established stimulation protocols were applied. A control condition of assembly via spheroid sedimentation in a curved well without any magnetic forces was also included.

**Figure 5.**
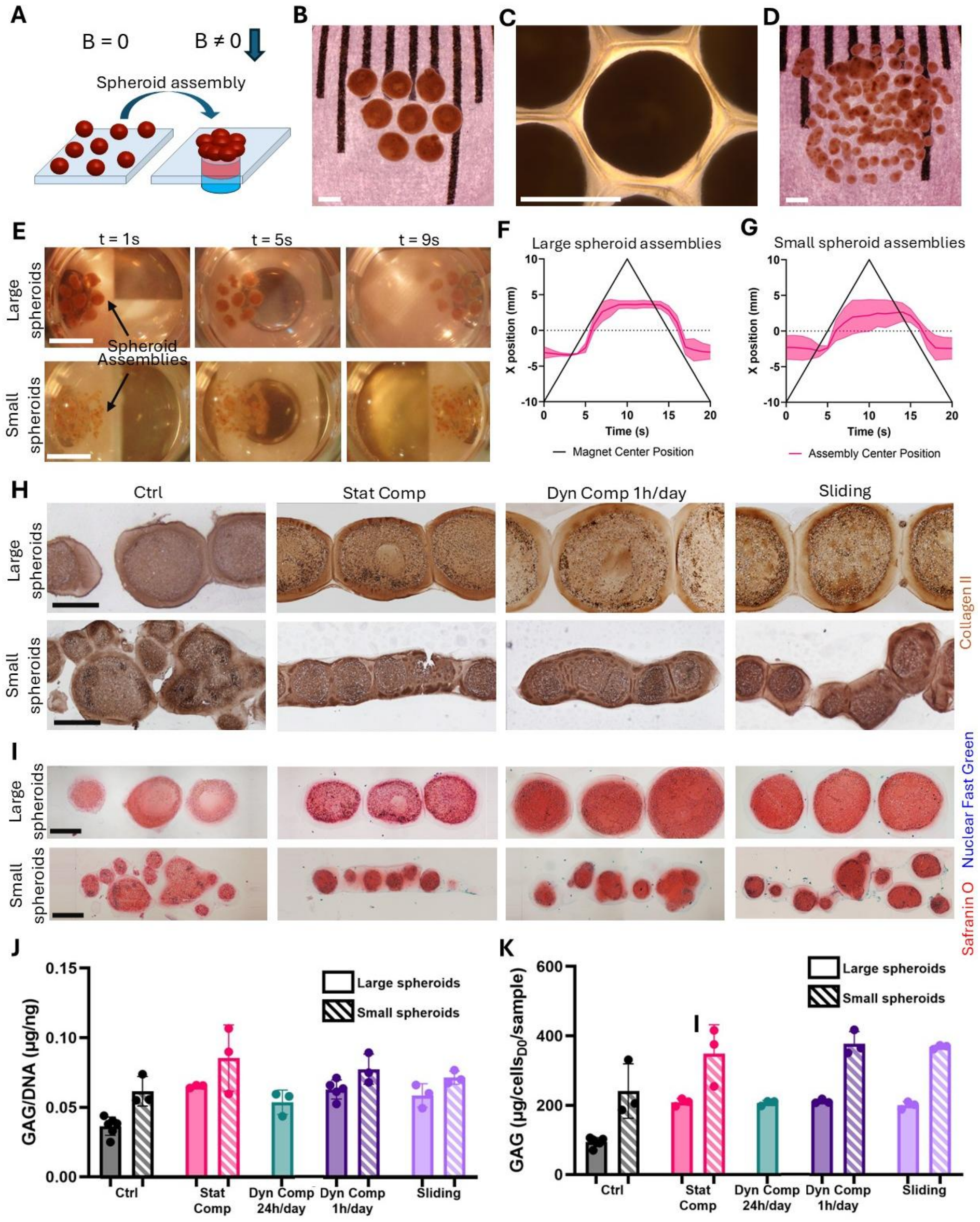
Magnetic assembly of cartilage spheroids. (A) Schematic illustration of the magnetic assembly process that takes place at day 14. (B) Top-view image of an assembly of large spheroids at day 28 (post spheroid formation) and (C) corresponding close-up image taken from below. (D) Top-view image of an assembly of small spheroids at day 28 of differentiation, 14 days after assembly (scale bar = 1 mm). (E) Time-lapse image sequence showing spheroid assemblies being dragged across the bottom of a culture well during half a cycle of horizontal magnetic stimulation (scale bar = 2 mm). Horizontal trajectories (X positions) of the magnet center and the center of assemblies formed from (F) large (n = 4) and (G) small (n = 3) spheroids during one cycle of horizontal magnetic stimulation on day 14. (H) Collagen type II immunostaining and (I) Safranin O staining, counterstained with Nuclear Fast Green, of tissue constructs formed from large and small foal ACPC spheroids, assembled on day 14 and cultured until day 28 under sedimentation (control), static magnetic compression, dynamic magnetic compression for 1 h per day, or dynamic sliding for 1 h per day (scale bar = 500 µm). (J) GAG/DNA content and (K) total GAG content normalized to the initial number of millions of cells used to form the spheroids, measured at day 28 in constructs assembled from large or small foal ACPC spheroids under the different stimulation regimens.

The first group of tissues was constituted of 8 larger spheroids made of 2.5 × 10^5^ cells (Figure 5B), which, due to magnetic compaction, formed honeycomb-like geometrical patterns at their interfaces (Figure 5C). The second group was made of 100 smaller spheroids made of 10^4^ cells (Figure 5D). By limiting the overall number of cells and spheroids, both assembly types could still be dragged across the wells by magnet motion (Figure 5E, Supplementary Movie 5). Sliding motion was more delayed and irregular for assemblies (Figure 5F), especially those made of smaller spheroids (Figure 5G), most likely due to the different force distribution in these larger tissues.

In all conditions, collagen type II (Figure 5H) and GAGs (Figure 5I) were present throughout the foal ACPCs tissue assemblies after a month, with the former more present in the outer regions around the original spheroids and the latter more present at their cores. Spheroids under compression, especially dynamic, led to evenly spaced spheroid positioning and improved fusion whereas sedimentation led to irregular fusion and organization. In the case of tissues made from adult ACPCs, spheroid fusion appeared to be more efficient, with the original spheroid shapes mostly indiscernible (Supplementary Figure 6A). Original spheroids remained visible within foal ACPCs tissues, which could be explained by a higher matrix production capacity. Moreover, small spheroid assemblies led to visibly improved GAG production for the adult cells. Biochemical assays showed for both donors that smaller spheroid assemblies resulted in higher GAG/DNA contents than their larger spheroid counterparts (Figure 5J, Supplementary Figure 6B), with a stronger difference when considering the overall GAG content divided by the original number of cells (Figure 5K, Supplementary Figure 6C). Stimulation also led to improved GAG/DNA contents, although no significant difference between stimulation conditions could be observed, for both spheroid sizes.

In the tissue assemblies, alignment followed mostly the original curved shape of the spheroids, appearing perpendicular to the surface at the core and parallel at the surface, resulting in arch-like patterns when spheroids fuse together (Figure 6A). This was most visible in assemblies made of small adult ACPC spheroids under stimulation, where the original spheroids almost fully fused, and their initial contour completely disappeared, especially under dynamic compression (Supplementary Figure 7). For foal ACPCs, fiber orientation at the core of the spheroids also appeared perpendicular in stimulated tissues (Figure 6B). This alignment was even further enhanced at the core of smaller spheroids, especially under loading (Figure 6C).

**Figure 6.**
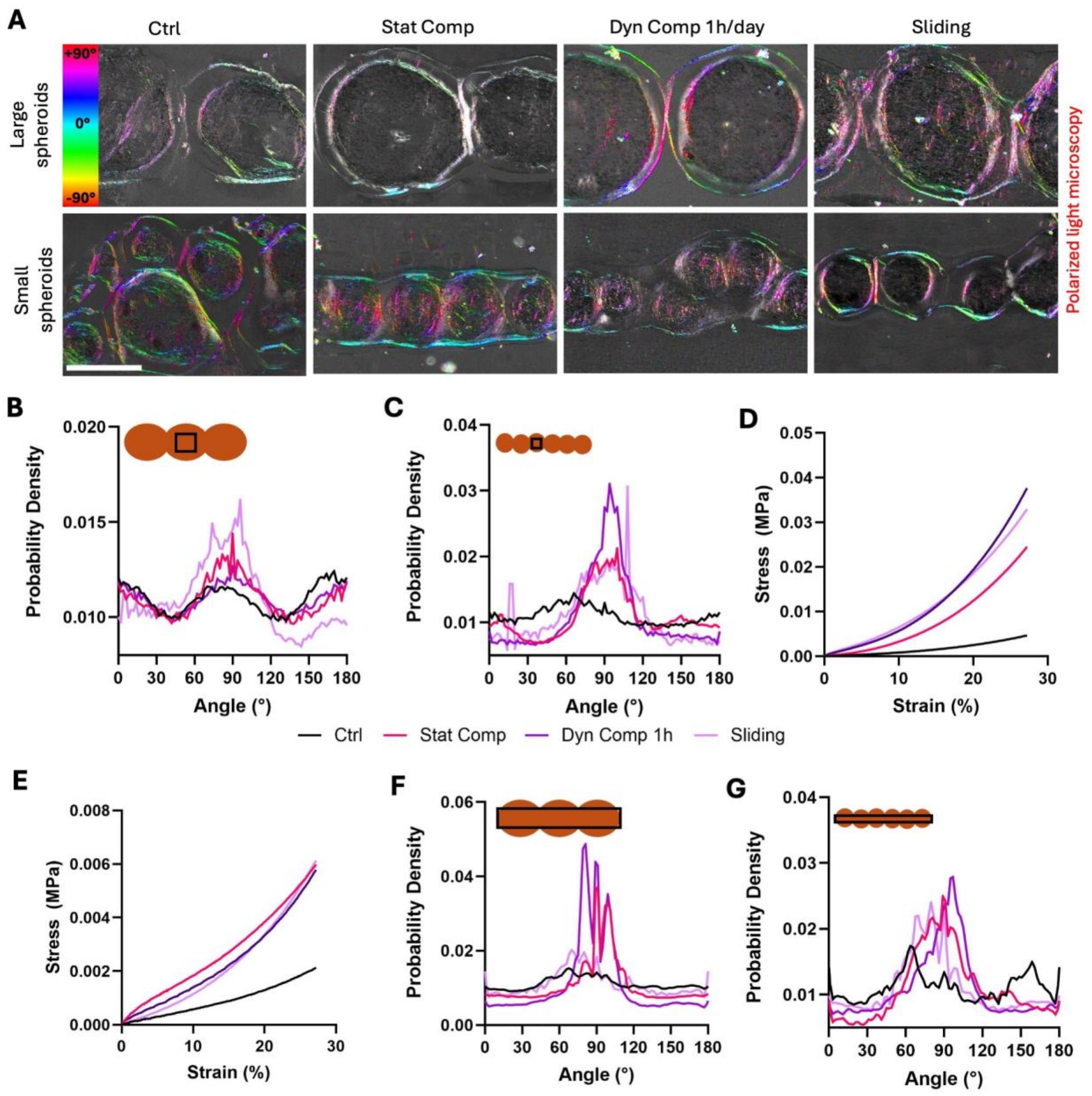
Spheroid size and stimulation regimen influence the structural and mechanical properties of tissue assemblies. (A) Collagen orientation maps derived from Picrosirius Red staining imaged under polarized light of 28-day-old tissue assemblies formed from large or small foal ACPC spheroids, assembled and stimulated from day 14 under sedimentation (control), static magnetic compression, dynamic magnetic compression for 1 h per day, or dynamic sliding for 1 h per day (scale bar = 500 µm). Collagen orientation distributions measured within the core of an individual spheroid in the assembly at day 28, following sedimentation (control), static compression, dynamic compression for 1 h per day, or dynamic sliding for 1 h per day, in assemblies formed from (B) large and (C) small spheroids. Stress-strain curves of 28-day-old tissue assemblies subjected to different stimulation regimens from day 14, formed from (D) large or (E) small spheroids. (For large spheroid assemblies n=3 for sedimentation, 3 for static compression, 4 for dynamic compression and 4 for sliding; for small spheroid assemblies n=4 for sedimentation, 3 for static compression, 2 for dynamic compression and 3 for sliding). Collagen orientation distributions measured across the entire central region of the assembly, including inter-spheroid junctions, at day 28, following static compression, dynamic compression for 1 h per day, or dynamic sliding for 1 h per day, in assemblies formed from (F) large and (G) small spheroids. Schematic illustrations accompanying the orientation distributions indicate the regions analyzed.

Stimulation, notably dynamic, improved tissues’ mechanical behaviors (Figure 6D). However, assemblies displayed lower mechanical properties than individual spheroids, especially when decreasing spheroid size (Figure 6E). At equal compression strains, the stress for large spheroid assemblies was 3 to 4 times smaller than their individual spheroid counterparts, while between large and small spheroid assemblies there was a 5-fold difference. Despite the improved alignment and GAG production, these lower mechanical properties might be due to a higher number of interfaces between the original spheroids, as well as the increased possibility for dislocation of the initial units of the tissue. For control assemblies aggregated by sedimentation, the difference with individual spheroids was even higher, most likely due to their more irregular aggregation.

When looking at the orientation of the fibers throughout the core region of the assemblies, including the junctions, assemblies of larger spheroids (Figure 6F) displayed a stronger perpendicular alignment than small spheroid assemblies (Figure 6G). This might indicate that despite a weaker alignment at the center of the spheroids, the alignment at the junctions also impacted the response to deformation.

### e. Early stimulation improves matrix production

The following experiments focused on tissue stimulation at earlier timepoints. Already by day 14, spheroids stimulated since day 1 had a GAG/DNA content 2 to 3 times higher than controls (Figure 7A, Supplementary Figure 8), matching the values usually obtained on day 28 without stimulation. Spheroids stimulated from day 7, also displayed increased GAG/DNA contents, although not as high. Moreover, the stimulated spheroids had a significantly larger diameter compared to non-stimulated spheroids by day 14 (Supplementary Figure 9).

**Figure 7.**
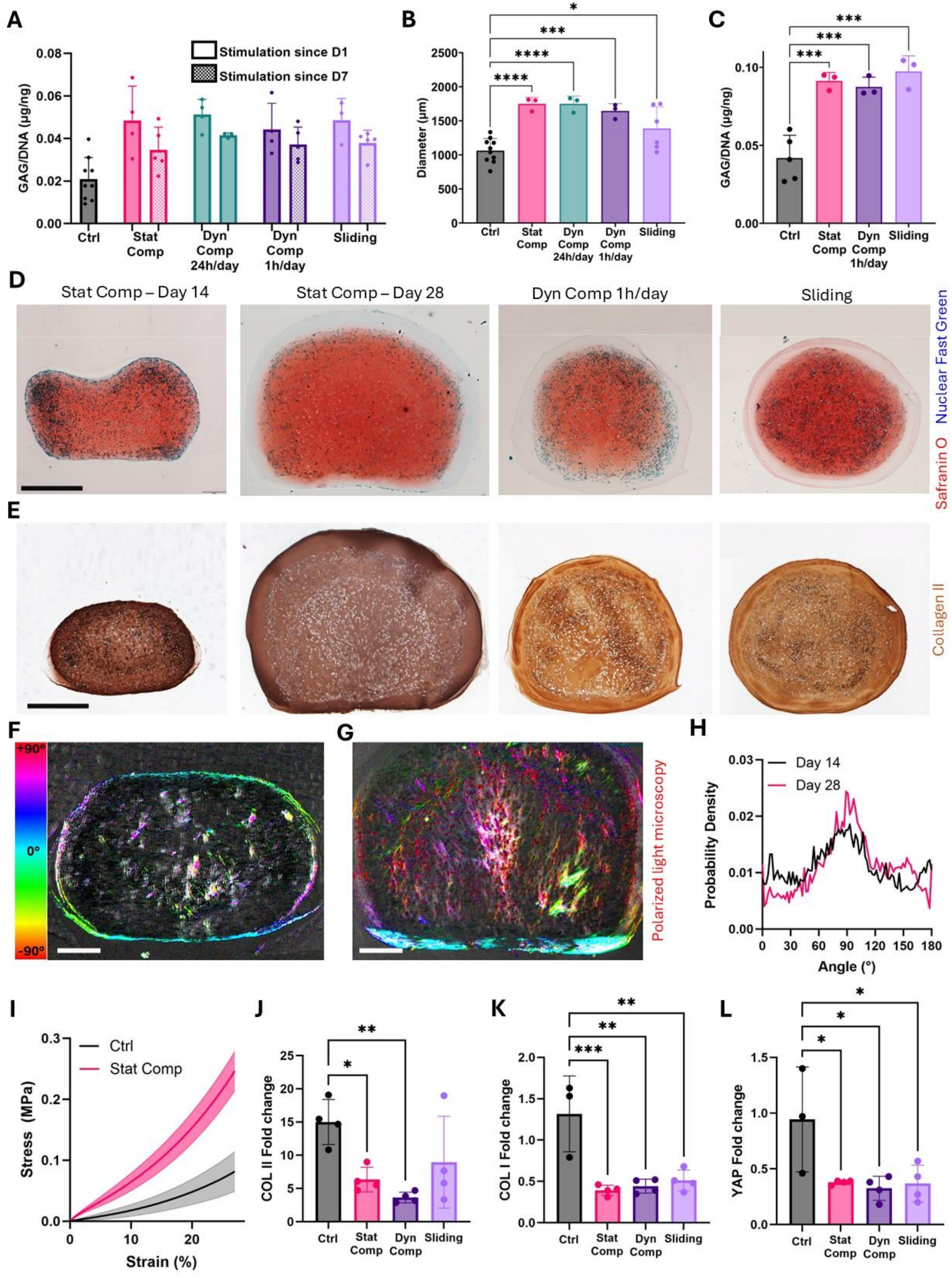
Early magnetic stimulation accelerates chondrogenic differentiation. (A) GAG/DNA content at day 14 in foal ACPC spheroids stimulated from day 1 or day 7. (B) Diameter of foal ACPC spheroids at day 28, following stimulation from day 1 with static compression, dynamic compression (24 or 1 h per day), or dynamic sliding (1 h per day). (C) GAG/DNA content at day 28 in spheroids stimulated from day 1. (D) Safranin O staining, counterstained with Nuclear Fast Green, and (E) collagen type II immunostaining of spheroids subjected to static compression from day 1 (collected at days 14 and 28), dynamic magnetic compression for 1 h per day (collected at day 28), or dynamic sliding for 1 h per day (collected at day 28) (scale bar = 500 µm). Collagen orientation maps derived from Picrosirius Red staining imaged under polarized light of spheroids subjected to static compression from day 1 and collected at (F) day 14 and (G) day 28 (scale bar = 200 µm). (H) Collagen orientation distributions of spheroids subjected to static compression from day 1 and collected at days 14 and 28. (I) Stress–strain curve of spheroids collected on day 28 and stimulated since day 1 (n=4) and compared to controls (n=11). Fold changes in the expression of (J) collagen type II, (K) collagen type I and (L) YAP in foal ACPC spheroids after 1 h of static compression, dynamic compression, or dynamic sliding on day 1, relative to expression levels at day 0.

After a month, spheroids’ diameters were up to 75% larger than controls (Figure 7B) and, once again, no increased cell death was observed due to loading (Supplementary Figure 10). In terms of GAG/DNA content, the difference between non-stimulated and stimulated foal tissues was even higher than for tissues stimulated since day 14, with approximately 0.09 µg/ng for sliding since day 1, compared to 0.07 µg/ng for sliding since day 14 (Figure 7C). In the case of adult ACPCs, the overall GAGs also increased, reaching values much times higher than in the controls (Supplementary Figure 11).

While stimulation starting on day 14 appeared to be most impactful in the case of dynamic compression and sliding, static compression starting on day 1 resulted in GAG productions similar to those obtained with dynamic stimulation. All tissues displayed a GAG-rich core, while a layer with less GAGs and less cells formed around it after two weeks (Figure 7D, Supplementary Figure 11C). This layer, along with the rest of the tissue, appeared rich in collagen type II (Figure 7E). Early stimulation also led to improved perpendicular collagen fiber alignment, already present in the core of spheroids at day 14 (Figure 7F) and even further enhanced by day 28 (Figure 7G-H). The superficial region in contact with the surface of the well displayed a particularly strong parallel alignment, resulting in two zonal perpendicular orientations in the tissue, like the arch-like patterns present in native cartilage. Spheroids under static compression since day 1 outperformed those stimulated by sliding since day 14 by approximately 50% for mechanical testing, in terms of stress at the same strain level (Figure 7I).

Gene expression was analyzed following the first hour of stimulation on day 1. All conditions showed increased expression compared to day 0 for TRPV4 (Supplementary Figure 12), a mechanosensitive channel that is activated under physiological loading conditions, thus regulating the intracellular influx of Ca^2+^ and stimulating the overexpression of SOX9 and collagen type II^30–32^. Supporting this finding, collagen type II was also upregulated in all conditions, albeit control samples showed a higher fold change compared to stimulated samples (Figure 7J). On the other hand, collagen type I was slightly upregulated in control samples, while stimulated samples showed a decrease in fold change (Figure 7K). This could indicate that stimulated microtissues are differentiating towards a hyaline-like cartilage phenotype, while controls are more fibrocartilage-like. Finally, YAP showed a decreased expression in loaded samples^33^ (Figure 7L). This might be related to the effect of stimulation on the inhibition of the Rho/ROCK signaling pathway that induces the inactivation of YAP. This then translates into an increase of the differentiation, specifically towards the chondrogenic phenotype as previously demonstrated for MSCs and human induced pluripotent stem cell derived chondrocytes^34–36^.

Stimulation from day 1 in assemblies was achieved by pre-constraining spheroids separately until assembly. Individual spheroids made from 2.5 × 10^5^ cells were initially loaded through static compression since day 1, assembled on day 14 and then stimulated with the aforementioned stimulation protocols. This initial constraint appeared to improve the maturation of the spheroids constituting the assemblies, resulting once again in groups of spheroids having cores with a strong GAG presence (Figure 8A) and collagen type II-rich surrounding layers (Figure 8B). Both at the core of spheroids (Figure 8C-D) and as a whole (Figure 8E), the tissues exhibited improved alignment in the perpendicular direction in the central region, especially following dynamic compression.

**Figure 8.**
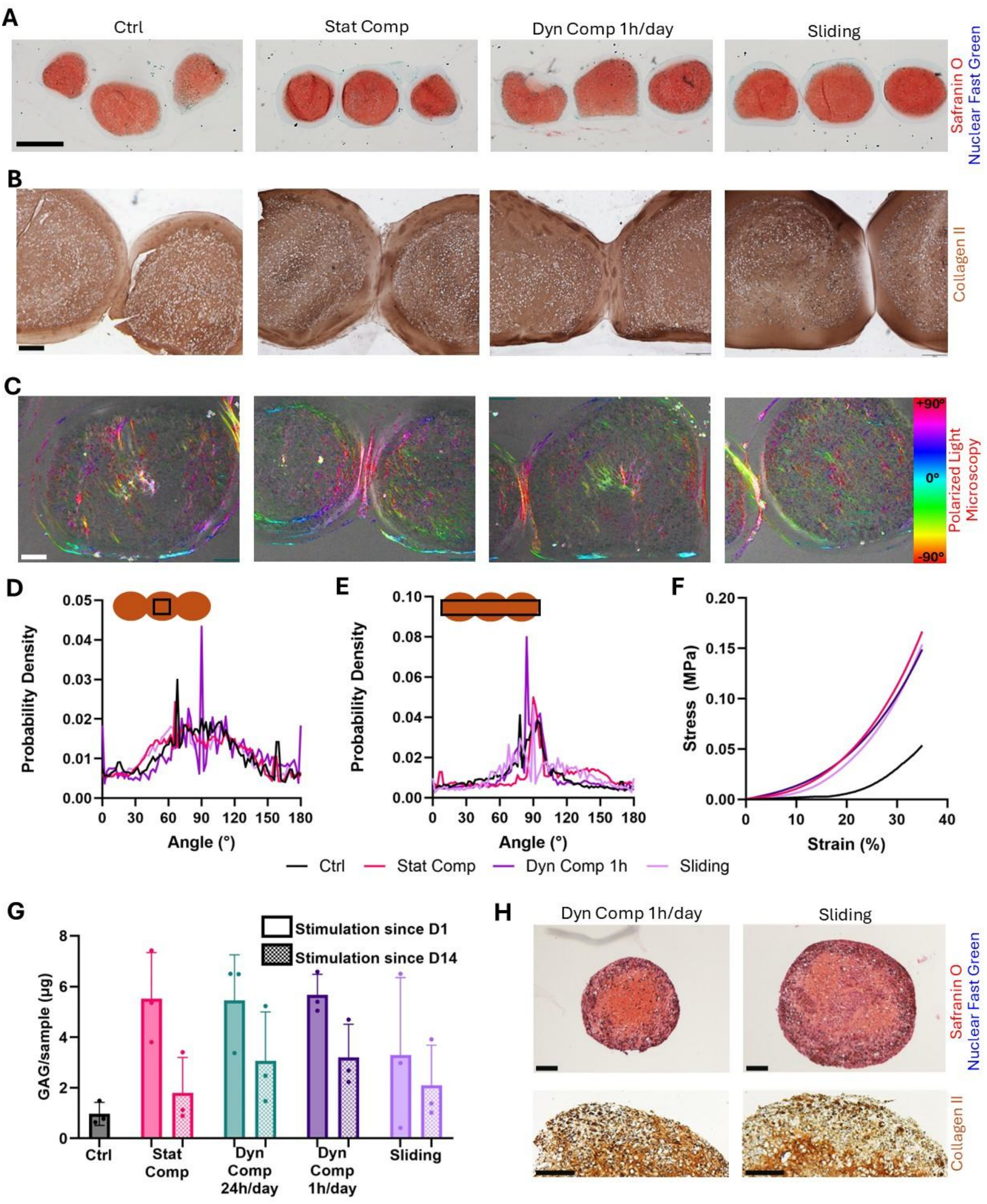
Exploring the potential of early stimulation in complex contexts. (A) Safranin O staining, counterstained with Nuclear Fast Green (scale bar = 1 mm), (B) Collagen type II immunostaining, and (C) collagen orientation maps derived from Picrosirius Red stainings imaged under polarized light of 28-day old tissue assemblies formed from large foal ACPC spheroids, originally stimulated from day 1, and subsequently assembled on day 14 under sedimentation (control), static compression, dynamic compression for 1h per day, and dynamic sliding for 1h per day (scale bar = 200 µm). Collagen orientation distributions, (D) within the core of a single spheroid and (E) across the entire central region of the tissue assembly, and (F) stress-strain curves of tissue assemblies formed from previously mechanically stimulated foal ACPC spheroids. (G) Total GAG content of foal ACPC spheroids cultured until day 28 in the absence of chondrogenic differentiation factor TGF-β, which is otherwise included in the chondrogenic differentiation medium, and subjected to static compression, dynamic compression 24h and 1h per day, and sliding 1h per day from either day 1 or 14. (H) Safranin O staining, counter stained with Nuclear Fast Green, and Collagen type II immunostaining of foal ACPC spheroids stimulated from day 1 under static compression or dynamic sliding for 1 h per day (Scale bar = 100 µm).

Nonetheless, pre-constraining the spheroids could only be possible with larger spheroids and due to the increased layer of matrix produced, fusion appeared harder, notably under sedimentation alone. This could explain the much higher mechanical properties observed in stimulated assemblies compared to sedimentation (Figure 8F), even though mechanical stimulation since day 1 improved the mechanics of all conditions.

Finally, the impact of early stimulation was investigated in tissues without exposure to chondrogenic differentiation factor TGF-β. Although it greatly diminished the amount of overall GAGs produced per sample, actuation led to a 6-fold increase when applied since day 1 (Figure 8G), against only a 2-fold increase for static compression and 3-fold for dynamic compression applied since day 14. Similar tendencies observed in the presence of TGF-β are present in its absence, notably regarding the higher impacts of early stimulation and of dynamic actuation at later timepoints. Although the tissues were much smaller (Figure 8H), histology also confirmed the presence of a GAG-rich matrix at the core of the stimulated spheroids and collagen type II could also be observed throughout the tissues. Without TGF-β, adult ACPCs spheroids were unable to produce GAGs but stimulation helped them to regain some of their matrix producing capabilities (Supplementary Figure 13).

## III. Discussion

In this study, several magnetic bioreactors, directly applying magnetic forces to magnetically labeled tissues, were developed to investigate the impact of mechanical stimulation on the maturation and assembly of cartilage tissues *in vitro*.

This approach notably provides a new toolkit for mechanical stimulation of bioengineered constructs. Current existing bioreactors usually apply forces via direct contact with an engineered construct or an explant, often using a piston^37,38^, which can be translated horizontally^39,40^ or replaced by a rolling ball^41,42^ to include shear stress. Liquid-based bioreactors can also exploit hydrostatic pressure^43^ to apply compression and fluid flow^44^ to induce shear stress. Although many types of bioreactors exist, they often share the same limitations. The complexity of these actuation systems often makes them bulky and technically demanding, limiting long term use and throughput^45^, especially in a sterile environment^40^.

Remote magnetic actuation clearly separates the samples, remaining within the multiwell-plate, and the external motorized magnets that apply forces, while allowing parallel stimulation by using arrays of magnets. The use of magnetic forces enables direct stimulation of any magnetically responsive construct, making it possible to load very small or geometrically complex constructs, from magnetically labeled gels or scaffolds to spheroids or even cells^13,46–50^. Indeed, stimulation of objects smaller than spheroids is usually done in bulk, mostly in spinner flasks^51,52^. Moreover, direct magnetic stimulation makes it possible to probe the maturation of purely cellular tissues, without any interference from a scaffold^53^.

Importantly, characterization of the magnetic field, magnetic gradient and iron content within the tissues provides a quantitative framework to estimate the forces and stresses applied during stimulation, whereas many existing bioreactor studies primarily report imposed deformations and rarely quantify the resulting forces^54^.

This also raises one of the two main limitations of the present systems. Indeed, magnetic stimulation cannot deform samples indefinitely, as forces are limited by the strength of the magnet and sample magnetization. Nonetheless, the forces reached here were sufficient to apply visible deformations on the tissues, up to 30% at early timepoints, and to induce significant changes in tissue maturation. Moreover, excessive mechanical stimulation can impair chondrogenesis^55–57^, suggesting that moderate-force magnetic stimulation may in fact be advantageous.

The second limitation is related to the use of magnetic iron oxide nanoparticles, as iron internalization can potentially impact cellular metabolism. The present study has investigated the effect of sequential incubations on viability and differentiation, without observing a negative side effect. While past studies have shown that these nanoparticles remain in endosomes and are usually degraded overtime by the cells’ iron handling machinery^58,59^, additional studies will be required to fully characterize potential interactions between nanoparticle degradation and cellular metabolism. It should also be noted that iron nanoparticles have already undergone various investigations, as they were originally developed as contrast agents for MRI, such as the FDA approved treatment Ferumoxytol^60^. Combined with results of existing studies on their use for bioengineering^25,61^, this would suggest that they have a strong potential for the viable magnetic manipulation of living cells and tissues in the context of biofabrication.

In addition to bioreactor types, there is also a lot of diversity when it comes stimulation regimen. Selecting dynamic loading regimens is considerably more complex than static stimulation, as amplitude, frequency, duty cycle and duration can all vary, resulting in an almost limitless range of stimulation paradigms^54,62–64^. Past observations informed the use of dynamic compression cycles of 6 s ^65^ applied either continuously or for 1 h per day, allowing comparison between sustained and intermittent stimulation^66,67^. As joints also undergo sliding movements associated with shear stresses, magnetic sliding of the spheroids appeared to be an appropriate strategy to reproduce this aspect of physiological loading^68^. While the protocols selected here were guided by previous studies and physiological values, many additional loading regimens could be explored using magnetic bioreactors. Future studies could therefore further investigate the stimulation conditions that maximize cartilage maturation.

The first observations made by stimulating tissues at day 14 concord with existing literature, notably regarding the positive effect of dynamic mechanical stimulation on GAG and collagen production^54^, especially with multidirectional forces. The similar results obtained by stimulating 1h per day or all day long also indicate that constant loading is not required to activate the full potential of stimulation. Further investigation would nonetheless be required to establish exactly how short and sparse these stimulations need to be^69^. When it came to spheroid assemblies, interestingly the type of stimulation, whether it was dynamic or static, did not matter as much, despite previous observations once again highlighting the added benefits of dynamic stimulation^68^.

This also echoes the more surprising results obtained when stimulating from day 1 onwards. Indeed, early stimulation resulted in much higher GAG production, across all conditions. Initially thought as only detrimental to chondrogenesis^70^, more recent studies have shown that the impact of early stimulation is more nuanced^65^. Nonetheless, some still show a more negative impact^71,72^, with reduced GAG and collagen production at early timepoints, especially for static compression. However, here static compression had a very strong positive impact on chondrogenesis, identical to the one achieved with early dynamic stimulation.

This could possibly be due to the lower amplitude of stresses applied, as the magnetic stimulation is not strain controlled. Another possible explanation is the way the forces are applied. Indeed, when forces are transmitted through physical contact, their application is very heterogeneous, especially at earlier timepoints when tissues are more malleable. Magnetic forces being volumetric, every magnetic cell in the vicinity of the magnet will be subjected to them^29^.

Moreover, both foal and adult cell types showed the same response, even in the absence of TGF-β. The progenitor nature of these cells could also be at play^73^. Indeed, most previous studies focused on tissues engineered with chondrocytes and mesenchymal stem cells. ACPCs might react differently to stimulation. Early stimulation might activate a pathway that weakens over maturation time otherwise. Further investigations would be required to better understand the exact mechanism at play here. Indeed, PCR results on samples collected immediately after stimulation could only provide partial information. While YAP and collagen type I expression decreased compared to controls, collagen type II and mechanotransducive channel TRPV4 were less overexpressed than the controls. A higher number of timepoints would likely be required to precisely map the evolution of chondrogenic gene expression following stimulation over time^40^. Nonetheless, the increased GAG production, enhanced morphology and mechanical properties all point towards a much-improved differentiation with early stimulation.

Along with enhancing matrix production, one of the key challenges in cartilage tissue engineering is to better control collagen alignment^3,74^. In most cases, alignment is either achieved using existing geometrical cues^14^ or by assembling microtissues^16^, while the impact of mechanical stimulation on fiber alignment is still unclear. Some have explored the effect of loading on fiber reorganization within a gel^75^, while others have established that forces can align the superficial layer of a tissue^76^. However, few have been able to reproduce multi-zonal alignment that mimics arch-like patterns from mechanical stimulation alone^77^.

Early magnetic stimulation resulted in tissues with a strong alignment with a bi-layer orientation, resembling native cartilage’s arch like structures, albeit with a 180° rotation. This demonstrates that magnetic stimulation can induce such an organization, even from originally purely cellular tissues.

Since collagen fibers tend to align along the superficial layer of cartilage aggregates, spheroid assembly has usually been a more established way to create alignment^78,79^. However, multiple irregular orientation zones can often appear, such as what was observed with sedimentation. To re-establish alignment other directional cues can be applied, such as a vertical gradient of chondrogenic factors^16^. However, few studies have tried to combine spheroid assembly and stimulation simultaneously, most likely because stimulation based on direct contact would likely undermine fusion.

Here, magnetic forces not only stimulate each spheroid individually, but they also force them to aggregate together^50^, possibly explaining the improved alignment and mechanics. Moreover, as the spheroids are attracted towards the bottom of the well, this tended to create a uniform layer of evenly spaced spheroids, especially for smaller ones.

However, their smaller sizes and larger number made it difficult to pre-constrain them since day 1. A system leveraging an array of magnetic micropatterns, similar to the one used to produce several thousand spheroids in a few hours in a previous study^24^, could potentially be used to produce and stimulate smaller spheroids individually, that would later be assembled.

Magnetic stimulation provides a versatile platform to investigate cartilage mechanobiology while simultaneously enabling tissue biofabrication. Moreover, this study demonstrates its ability to control both matrix production and matrix organization, two features that are rarely achieved simultaneously in scaffold-free cartilage tissues. Beyond providing insights into cartilage formation mechanisms, remote magnetic actuation may eventually offer new opportunities for cartilage repair. Magnetic forces could potentially guide implanted cells or spheroids towards a defect site, maintain them locally and enhance their integration with surrounding tissues. Collectively, these findings establish magnetic tissue engineering as a powerful strategy to study, engineer and potentially repair cartilage through the spatiotemporal control of mechanical cues.

## IV. Materials and Methods

### Cell isolation and culture

ACPCs were isolated from the knee joints of equine specimens (Equus ferus caballus), a juvenile one (less than one year old) and an adult one, donated to science to the Faculty of Veterinary Medicine of Utrecht University. All donated tissues were handled with respect to the guidelines of the Ethical and Animal Welfare Committee of Utrecht University. Cartilage samples were enzymatically digested, first with 0.2% Pronase for 2h and then overnight with 0.075% Collagenase II. ACPCs were selected within the isolated cells based on their ability to adhere to fibronectin coatings (10 µg/mL) and to form colonies.

ACPCs were then expanded in proliferation medium consisting of DMEM (Gibco, 31966) supplemented with 10% fetal bovine serum (Westburg, CA FBS-HI-11A), 1% Penicillin Streptomycin (Gibco, 15140-122), 1% non-essential amino acids (Gibco, 11140-050), 1% ascorbic acid 2-phosphate (Merck, A8960), and 5 µL/mL basic fibroblast growth factor (Bio-Techne, 233-FB). Cells were passaged when reaching 50 to 80% confluence, up to passage 4.

After expansion and eventually magnetic labeling, ACPCs were detached using 0.05% Trypsin-EDTA Tryple. They were then centrifuged into spheroids in agarose wells. For individual spheroids, eight 2 mm-wide wells were molded in the well of a 6-well plate by stamping 4% agarose in PBS with a 3D printed stamp. A solution with 4 million cells was then added in a overall culture well, resulting in 5 × 10^5^-cells per agarose well.

From spheroid formation to harvesting, tissues were cultured in chondrogenic differentiation medium, made of DMEM (Gibco, 31966) supplemented with 1% Penicillin Streptomycin (Gibco, 15140-122), 1% ITS Premix (Corning, 354352), 1% ascorbic acid 2-phosphate, 1% HEPES buffer (1 M; Gibco, 15630-080), 0.1 µM dexamethasone (Sigma-Aldrich, D8893), and 10 ng/mL recombinant TGF-β1 (PeproTech, 100-21). When tissues were collected for stimulation or assembly, they were placed in the well of a suspension 48-well plate treated just before for 1 h with anti-adherence solution (STEMCELL Technologies).

### Magnetic labeling of cells

Cells were labeled by exposing them to citrate-coated iron oxide nanoparticles, made, as previously described using the iron salt co-precipitation method^25^. Past studies^24,25^ showed that these nanoparticles displayed a diameter of approximately 8 nm, a zeta potential of −35 mV and a saturation magnetization of 65 emu/g.

To induce cellular iron internalization, a magnetic labeling solution was prepared by adding to RPMI medium (Gibco) nanoparticles at a concentration of 2 mM of iron and 2 mM citrate to prevent nanoparticles precipitation. After rinsing cells once with RPMI, they were incubated for 30 min with the labeling solution. They were rinsed with RPMI medium once and then placed back in proliferation medium. In the case of sequential labeling, the same incubation process was repeated once a day over three consecutive days. Except for Live/Dead staining, which was performed immediately after the incubation (or the last one for sequential labeling), further manipulation of the cells for spheroid formation was performed the day following the last incubation.

### Quantification of cell and spheroid magnetization

Magnetization of cells and spheroids was assessed using the established principle of magnetophoresis^28^. Magnetic objects in a liquid are attracted towards a magnet and considering that acceleration is negligible, the magnetic force applied by the magnet on the object of interest is equal to the drag force, which can be calculated from the speed and the diameter of the object. The magnetic moment of the object, and subsequently the amount of iron present in it, can then be calculated from the magnetic force if the magnetic field and gradient are known, as previously described^25,28,80^.

To measure the amount of iron internalized per cell, cells were mixed in PBS and the solution was injected in a quartz cuvette with a 1 mm opening (Hellma). The cuvette was then placed next to a 25 x 15 x 6 mm^3^ N45 block magnet (Supermagnete), as shown in Supplementary Figure 1. The cells in suspension in the cuvette, moving towards the magnet, were filmed from below with a Leica DMI1 inverted microscope. The distance between the magnet and the window of observation was kept at 6.7 mm using a 3D printed part. The magnetic field in the window of observation was measured at 80 mT using a handheld Teslameter (TUNKIA TD8620). The magnetic gradient was calculated at 13 T/m from the movement of M-280 Dynabeads, whose magnetization curve has been previously measured^81^. Both the magnetic field and gradient values obtained experimentally were further confirmed using COMSOL simulations.

As spheroids were much larger and faster than individual cells, they were placed in PBS in the well of an IBIDI chip and filmed from the top using a Dino camera (Dino Lite AM4113ZT) to measure their speed towards the magnet at a distance of 11.2 mm. At this distance the magnetic field and gradient were measured to be 42.5 mT and 5.8 T/m respectively.

### Development and use of magnetic bioreactors for spheroid stimulation

Four different magnetic bioreactors were engineered using PLA parts designed on Autodesk Fusion and 3D printed with a Bambu Lab 3D printer, 6 x 6 mm cylindrical N45 magnets (Supermagnete) and motors (Actuonix, L12-30-210-6-R) automatically actuated by an Arduino, itself controlled by a computer via a Python program.

The first actuator, shown in Supplementary Figure 3, was meant to be used in a non-sterile environment to visualize spheroid deformation under magnetic loading in a reservoir with a 150 um-thick coverslip at the bottom and one on the side. The magnet was actuated to move below the spheroid until contact with the coverslip, therefore up to 150 µm away from the bottom of the spheroid. The vertical deformation of the spheroid was filmed through the side coverslip using a Dino camera (Dino Lite AM4113ZT).

The following bioreactors, displayed in Supplementary Figure 4, were meant to stimulate tissues in a sterile 48-well plate over extended periods of time. The static bioreactor was an array of 48 magnets on top of which a 48-well plate could be clipped. Each magnet was in direct contact with the bottom of a well. The dynamic vertical bioreactor consisted of two arrays of 24 magnets, each actuated independently to move vertically below each side of a 48-well plate clipped onto the overall structure. The magnets were cyclically moving vertically between 0 and 6 mm away from the bottom of the plate at a speed of 2 mm/s, for 1 h per day on one side and all day long on the other. The dynamic horizontal bioreactor consisted of two rows of 8 magnets actuated to move over 20 mm at 2 mm/s from one side of a well in the plate to another, 1 h per day. Spheroids and assemblies were filmed sliding in this bioreactor either from the top or the side using a Dino camera.

### Magnetic assembly of spheroids

Two types of spheroid assemblies were made, either with large spheroids or with small spheroids. Large spheroids were made using the same wells as the individual spheroids, using 2 million cells for a group of 8 agarose wells, resulting in 2.5 × 10^5^ cells per spheroid, while the small spheroids were made by adding 1 million cells to a group of 100 0.8 mm-agarose wells, resulting in 10^4^ cells per spheroid. On day 14, each group of spheroids was collected and placed in the well of a 48-well plate. The plate was then placed on top of the static bioreactor for 2 h, leading to the aggregation of 8 large spheroids or 100 small spheroids into a single cohesive tissue. The assemblies were then stimulated using either static compression, dynamic compression 1h per day or all day long, and dynamic sliding 1h per day. A control group for each spheroid size was not stimulated, nor assembled, with magnetic forces and instead was placed in a curved well to assemble under sedimentation.

### Simulation of magnetic fields

Magnetic field and gradients generated by the magnets of the magnetophoresis system and the magnetic bioreactors were simulated using COMSOL with the Magnetic Field No Currents module.

### Histology and immunohistochemistry

Samples collected for histology were fixed with 4% Paraformaldehyde in PBS for 1 h. They were then processed by a tissue processor with progressively more concentrated ethanol solutions and xylene and eventually embedded in paraffin. To better preserve the morphology of the tissues during this process, they were embedded in 4% low-melt agarose before tissue processing. In the case of magnetically stimulated tissues, they were embedded even before fixation under magnetic stimulation, to know in which direction the tissue was stimulated after processing. Samples embedded in paraffin were then cut in the transverse plane in 5 µm-thick sections using a microtome, placed on glass slides, incubated 30 min on a hot plate at 60°C and then at 37°C overnight. Samples were later deparaffinized using xylene and progressively less concentrated ethanol solutions, after which the different stainings were performed.

Proteoglycan production was assessed by staining samples with 0.125% aqueous Safranin O for 5 min, counterstained with 0.4% Nuclear Fast Green for 4 min and Weigert’s Hematoxylin for 5 min.

The collagen content in the samples was shown by staining them with a Picrosirius Red solution made of 0.1% (w/v) Sirius Red in picric acid for 1 h, following a 10 min counterstain with Weigert’s Hematoxylin.

Iron present in the tissues was highlighted using Perl’s Prussian blue staining, by placing samples in an aqueous solution with 0.5 N hydrochloric acid and 0.25% w/v potassium hexacyanoferrate (II) trihydrate for 10 min, following a 5 min counterstain in 0.125% aqueous Safranin O.

Collagen II staining was done using immunohistochemistry. Sections were blocked using 0.3% H₂O₂ for 10 minutes and rinsed with 0.1% Tween in PBS. After two successive antigen retrieval steps of 30 min at 37 °C, first with pronase (1 mg/mL, Roche) and then with hyaluronidase (10 mg/mL, Sigma H2126), samples were blocked with 5% BSA in PBS for 30 min and incubated overnight with 1:100 mouse monoclonal primary antibody (DSHB[KJ11.1], II-II6B3) in 5% BSA in PBS at 4 °C. Negative controls for each sample were made by not adding the primary antibody to the BSA solution. The following day sections were rinsed with 0.1% Tween in PBS and incubated in a 5% BSA solution with 1:100 goat anti-mouse IgG HRP secondary antibody (Dako, P0447), after which they were developed using DAB peroxidase substrate solution (Dako, K3468). The reaction was stopped with Milli-Q water. Then, sections were counterstained with Mayer’s Hematoxylin.

Following all staining protocols, samples were dehydrated using progressively more concentrated ethanol solutions and xylene, after which they were mounted using Eukitt medium.

### Live/Dead staining

Live/Dead staining was performed to assess the viability of magnetically labeled cells, immediately after the last nanoparticles incubation, and stimulated samples, at the end of the culture period. In both cases, samples were incubated in PBS with 0.5 µL/mL Calcein AM and 2 µL/mL ethidium homodimer-1 (ThermoFisher Scientific) for 30 min at room temperature away from light, after which it was imaged.

### Microscopy and image analysis

Following histology and immunohistochemistry staining, sections were imaged using an Olympus BX51 microscope in brightfield.

To assess the orientation of collagen fibers, sections stained with PicroSirius Red were also imaged under polarized light with the same microscope equipped with a rotatable analyzer. As previously done^14^, polarized light microscopy images were taken at 0, 22.5 and 45°. All three were then superposed on FIJI. The OrientationJ pluggin was used to produce color-coded maps of collagen orientation while the Directionality plugin was used to plot orientation distribution graphs.

Following Live/Dead staining, samples were imaged using a IX53 Thunder Leica microscope for both the red and the green channels. The area fractions of live and dead cells were measured using the thresholding and measure functions of FIJI.

Spheroid and assemblies were imaged using a Dino camera (Dino Lite AM4113ZT) placed either above the samples to measure horizontal displacement or on the side to assess vertical deformations and lateral rotation during sliding. Displacement and deformation videos were then analyzed using the analyzed particles module of FIJI. Rotation of spheroids was analyzed by manually tracking the positions of the center of the tissue and one morphological feature on top of it during sliding motion.

### Biochemical assays

Samples collected for biochemical assays were freeze-dried overnight and then digested for 20 h at 60 °C in 200 µL papain solution composed of a buffer with 0.2 M NaH₂PO₄ and 0.1 M EDTA, supplemented with 1.57 mg/mL papain with an enzymatic activity of 7.75 units/mL and 1.57 mg/mL cysteine HCl.

Colorimetric Dimethylmethylene Blue (DMMB) assays were performed to measure the GAG content in the samples. Briefly, a fraction of each sample was diluted in a PBS-EDTA buffer. 100 µL of each solution was placed in a well in a 96 well plate, in duplicate. Additional wells were also filled with sequential dilutions of chondroitin sulfate (Sigma-Aldrich, C4384) to later establish a standard curve. After adding 200 µL of DMMB solution to each well, absorbances at 525 and 595 nm were measured, from which the ratio between both values was calculated and compared to the standard curve values.

The DNA content was measured using a commercial Picogreen kit (Thermofisher, P7589). Samples were diluted in TE buffer, wells for the standard curve were made using the provided standard DNA and 100 µL of Picogreen reagent was added to each well. The fluorescence value of each well at 485 nm emission and 520 nm emission was measured and compared to the standard curve values.

Hydroxyproline assays were done to assess the collagen content in spheroids. 100 µL of the papain-digested samples were freeze-dried once again overnight and then hydrolyzed by incubating them overnight at 108 °C with 100 µL of 4M NaOH. The following day, samples were exposed to 1.4 M citric acid, Chloramine-T reagent, and dimethylaminobenzaldehyde and their absorbance at 570 nm was measured, alongside hydroxyproline solutions in sequential dilutions to act as references for the standard curve.

All absorbance and fluorescence values were measured using a microplate reader (CLARIOStar Plus, BMG Labtech).

### Mechanical testing

Compression tests were performed on live spheroid and assembly samples, collected from the incubator just before the measure was done using a DMA (Q800 TA Instruments). Samples were placed between compression clamps, unconfined, and stress/strain curves were measured under strain control at a speed of 20% deformation per min up to 30%, with a preload of 0.001 N.

### Gene expression analysis

Total RNA was isolated by adding TRIzol™ Reagent and ceramic beads (2.8 mm in diameter, Qiagen) to the samples and homogenizing the samples using the TissueLyser III (3 min, 30 Hz, Quiagen). Then, 20% v/v chloroform was added, samples were vigorously mixed for 3 minutes and left at room temperature for 10 minutes. Samples were centrifuged at 12,000 g for 15 min at 4°C. The upper aqueous phase (containing RNA) was carefully transferred, mixed with an equal volume of 100% isopropanol, and incubated at room temperature for 10 min. RNA was pelleted by centrifugation at 12,000 g for 10 min at 4°C, washed with 75% ethanol (RNase-free), spun down at 7,500 g for 5 min at 4 °C. Then, supernatant was removed and pellets were air-dried. The pellets were resuspended in 20 µL RNase-free water and stored at −80 °C until use. RNA concentration and purity were determined using a NanoDrop spectrophotometer.

To prepare cDNA, the High Capacity cDNA Reverse Transcription Kit was used following manufacturer’s instructions. RT-qPCR was performed using the iTaq™ Universal SYBR® Green Supermix (BioRad). Gene expression was calculated using the 2^-ΔΔCt^ method with expression levels normalized to the housekeeping gene and the control sample expression levels. Primers sequences can be found in the Supplementary Table 1.

### Data visualization and statistical analysis

Microsoft Excel was used to analyze data and GraphPad Prism 11 (GraphPad Software, La Jolla, California) to represent them. Standard deviations were used as error bars. Significant differences between conditions were assessed with Anova tests with a 95% confidence interval. Statistical significance is indicated with * for P value < 0.05, ** for P < 0.01, *** for P < 0.001, and **** for P < 0.0001.

## Acknowledgements

This project received funding from the European Research Council (ERC) under the European Union’s Horizon Europe Research and Innovation Programme through the Re-COLL project (Grant Agreement No. 101142063) and the m2M project (Grant Agreement No. 101191729). The authors acknowledge financial support from the DRIVE-RM Summit Program (SUMMIT.1.027; Grant ID: 10.61686/UNMCB06049) and the Materials Driven Regeneration Gravitation Program (024.003.013; Grant ID: 10.61686/OUFSK90156), funded by the Dutch Research Council (NWO). The monoclonal antibody against collagen type II (II-II6B3), developed by T. F. Linsenmayer, was obtained from the Developmental Studies Hybridoma Bank (DSHB), created by the Eunice Kennedy Shriver National Institute of Child Health and Human Development (NICHD) and maintained by the University of Iowa, Department of Biology, Iowa City, IA, USA. We also thank Antonia Vasilopoulou and Jasmijn Korpershoek (University Medical Center Utrecht) for fruitful discussions on gene expression analysis, and Lisanne Dechant (University Medical Center Utrecht) and Eva Stronkman (ICAT) for their assistance with mechanical testing.

## Bibliography

1. Allen, K. D., Thoma, L. M. & Golightly, Y. M. Epidemiology of osteoarthritis. Osteoarthritis Cartilage 30, 184–195 (2022).

2. VI. Of the structure and diseases of articulating cartilages. Philos. Trans. R. Soc. Lond. 42, 514–521 (1743).

3. Malda, J., Groll, J. & van Weeren, P. R. Rethinking articular cartilage regeneration based on a 250-year-old statement. Nat. Rev. Rheumatol. 15, 571–572 (2019).

4. Liu, Y., Shah, K. M. & Luo, J. Strategies for Articular Cartilage Repair and Regeneration. Front. Bioeng. Biotechnol. 9, (2021).

5. Zhang, Y. et al. 3D-bioprinted anisotropic bicellular living hydrogels boost osteochondral regeneration via reconstruction of cartilage–bone interface. The Innovation 5, 100542 (2024).

6. Rhee, S., Puetzer, J. L., Mason, B. N., Reinhart-King, C. A. & Bonassar, L. J. 3D Bioprinting of Spatially Heterogeneous Collagen Constructs for Cartilage Tissue Engineering. ACS Biomater. Sci. Eng. 2, 1800–1805 (2016).

7. Liu, E., Zhu, D., Gonzalez Diaz, E., Tong, X. & Yang, F. Gradient Hydrogels for Optimizing Niche Cues to Enhance Cell-Based Cartilage Regeneration. Tissue Eng. Part A 27, 929–939 (2021).

8. Visser, J. et al. Reinforcement of hydrogels using three-dimensionally printed microfibres. Nat. Commun. 6, 6933 (2015).

9. de Ruijter, M. et al. Orthotopic equine study confirms the pivotal importance of structural reinforcement over the pre-culture of cartilage implants. Bioeng. Transl. Med. 9, (2024).

10. Pueyo Moliner, A., et al. Restoring articular cartilage: insights from structure, composition and development. Nat. Rev. Rheumatol. 21, 291–308 (2025).

11. Schinagl, R. M., Gurskis, D., Chen, A. C. & Sah, R. L. Depth-dependent confined compression modulus of full-thickness bovine articular cartilage. Journal of Orthopaedic Research 15, 499–506 (1997).

12. Hu, J. et al. Zonal Characteristics of Collagen Ultrastructure and Responses to Mechanical Loading in Articular Cartilage. Acta Biomater. 195, 104–116 (2025).

13. Demri, N., Descroix, S. & Wilhelm, C. Engineering anisotropic tissues: from structured scaffolds to magnetic actuation. Mater. Today Bio 103191 (2026) doi:10.1016/j.mtbio.2026.103191.

14. Pueyo Moliner, A., et al. Fabrication of Aligned Polycaprolactone Nanofibrillar Bundles to Control Cell-Mediated Collagen Deposition in Engineered Cartilage. Advanced Materials 38, (2026).

15. Lee, J. et al. Combinatorial screening of biochemical and physical signals for phenotypic regulation of stem cell–based cartilage tissue engineering. Sci. Adv. 6, (2020).

16. Peters, J. R. et al. Tissue growth as a mechanism for collagen fiber alignment in articular cartilage. Sci. Rep. 14, 31121 (2024).

17. Natenstedt, J., Kok, A. C., Dankelman, J. & Tuijthof, G. J. What quantitative mechanical loading stimulates *in vitro* cultivation best? J. Exp. Orthop. 2, (2015).

18. Bioreactor-Induced Compression in Scaffolds for the Enhancement of Cartilage Regeneration: A Systematic Review. Ann. Biomed. Eng. 54, 4132–4163 (2026).

19. Mirkhani, N., Christiansen, M. G., Gwisai, T., Menghini, S. & Schuerle, S. Spatially selective delivery of living magnetic microrobots through torque-focusing. Nat. Commun. 15, 2160 (2024).

20. Asgeirsson, D. O. et al. 3D magnetically controlled spatiotemporal probing and actuation of collagen networks from a single cell perspective. Lab Chip 21, 3850–3862 (2021).

21. Hwangbo, H., Chae, S., Ryu, D. & Kim, G. In situ magnetic-field-assisted bioprinting process using magnetorheological bioink to obtain engineered muscle constructs. Bioact. Mater. 45, 417–433 (2025).

22. Hu, K. et al. A Novel Magnetic Hydrogel with Aligned Magnetic Colloidal Assemblies Showing Controllable Enhancement of Magnetothermal Effect in the Presence of Alternating Magnetic Field. Advanced Materials 27, 2507–2514 (2015).

23. Xu, J. et al. Continuous magnetic-gradient hydrogel with augmented mechanical span and reverse-directional polysaccharides distribution for integrated repair of osteochondral defects. Compos. B Eng. 298, 112361 (2025).

24. Demri, N. et al. Remote Magnetic Microengineering and Alignment of Spheroids into 3D Cellular Fibers. Adv. Funct. Mater. 32, (2022).

25. Demri, N. et al. Magnetic Bioprinting and Actuation of Stretchable Muscle Tissue. Adv. Healthc. Mater. 10.1002/adhm.202503035 (2025) doi:10.1002/adhm.202503035.

26. Demri, N. et al. Magnetic bioprinting: shaping initial tissue geometry and probing tissue mechanics. Biofabrication 10.1088/1758-5090/ae6c5c (2026) doi:10.1088/1758-5090/ae6c5c.

27. Curcio, A. et al. Transformation Cycle of Magnetosomes in Human Stem Cells: From Degradation to Biosynthesis of Magnetic Nanoparticles Anew. ACS Nano 14, 1406–1417 (2020).

28. Curé, G., Demri, N., Péchoux, C., Van de Walle, A. & Wilhelm, C. Resolving femtogram-scale cellular nanomagnetism *via* high-gradient magnetophoresis of spheroids in microfluidic chips. Lab Chip 26, 5045–5059 (2026).

29. Perez, J. E., Jan, A., Villard, C. & Wilhelm, C. Surface Tension and Neuronal Sorting in Magnetically Engineered Brain-Like Tissue. Advanced Science 10, (2023).

30. O’Conor, C. J., Leddy, H. A., Benefield, H. C., Liedtke, W. B. & Guilak, F. TRPV4-mediated mechanotransduction regulates the metabolic response of chondrocytes to dynamic loading. Proceedings of the National Academy of Sciences 111, 1316–1321 (2014).

31. Eleswarapu, S. V. & Athanasiou, K. A. TRPV4 channel activation improves the tensile properties of self-assembled articular cartilage constructs. Acta Biomater. 9, 5554–5561 (2013).

32. Harissa, Z., Kim, Y., Dicks, A. R., Steward, N. & Guilak, F. Skeletal dysplasia-causing mutations in TRPV4 alter the chondrocyte transcriptomic response to mechanical loading. American Journal of Physiology-Cell Physiology 328, (2025).

33. Yamashita, A., Yoshitomi, H., Kihara, S., Toguchida, J. & Tsumaki, N. Culture substrate-associated YAP inactivation underlies chondrogenic differentiation of human induced pluripotent stem cells. Stem Cells Transl. Med. 10, 115–127 (2021).

34. Hallström, G. F. et al. Microenvironmental mechanoactivation through Yap/Taz suppresses chondrogenic gene expression. Mol. Biol. Cell 34, (2023).

35. Yamashita, A., Yoshitomi, H., Kihara, S., Toguchida, J. & Tsumaki, N. Culture substrate-associated YAP inactivation underlies chondrogenic differentiation of human induced pluripotent stem cells. Stem Cells Transl. Med. 10, 115–127 (2021).

36. Thai, V. L., Mierswa, S., Griffin, K. H., Boerckel, J. D. & Leach, J. K. Mechanoregulation of MSC spheroid immunomodulation. APL Bioeng. 8, (2024).

37. Aisenbrey, E. A., Bilousova, G., Payne, K. & Bryant, S. J. Dynamic mechanical loading and growth factors influence chondrogenesis of induced pluripotent mesenchymal progenitor cells in a cartilage-mimetic hydrogel. Biomater. Sci. 7, 5388–5403 (2019).

38. Oyama, S. et al. Cyclic compressive loading induces a mature meniscal cell phenotype in mesenchymal stem cells with an atelocollagen-based scaffold. Front. Bioeng. Biotechnol. 12, (2024).

39. Gangi, L. R. et al. A Friction Testing-Bioreactor Device for Study of Synovial Joint Biomechanics, Mechanobiology, and Physical Regulation. J. Vis. Exp. 10.3791/63880 (2022) doi:10.3791/63880.

40. Meinert, C., Schrobback, K., Hutmacher, D. W. & Klein, T. J. A novel bioreactor system for biaxial mechanical loading enhances the properties of tissue-engineered human cartilage. Sci. Rep. 7, 16997 (2017).

41. Bordbar, S. et al. Cartilage tissue engineering using decellularized biomatrix hydrogel containing TGF-β-loaded alginate microspheres in mechanically loaded bioreactor. Sci. Rep. 14, 11991 (2024).

42. Shahin, K. & Doran, P. M. Tissue engineering of cartilage using a mechanobioreactor exerting simultaneous mechanical shear and compression to simulate the rolling action of articular joints. Biotechnol. Bioeng. 109, 1060–1073 (2012).

43. Qiu, C. et al. In vitro phenotypically stable cartilage regeneration with mechanically adaptable microenvironment using a hydrostatic pressure bioreactor. Bioact. Mater. 60, 626–639 (2026).

44. Laganà, K., Moretti, M., Dubini, G. & Raimondi, M. T. A new bioreactor for the controlled application of complex mechanical stimuli for cartilage tissue engineering. Proc. Inst. Mech. Eng. H 222, 705–715 (2008).

45. Ladner, Y. D., Kasper, H., Armiento, A. R. & Stoddart, M. J. A multi-well bioreactor for cartilage tissue engineering experiments. iScience 26, 107092 (2023).

46. Gwisai, T. et al. Magnetic torque–driven living microrobots for increased tumor infiltration. *Sci*. Robot. 7, (2022).

47. Tognato, R. et al. A Stimuli-Responsive Nanocomposite for 3D Anisotropic Cell-Guidance and Magnetic Soft Robotics. Adv. Funct. Mater. 29, (2019).

48. Van de Walle, A., Perez, J. E. & Wilhelm, C. Magnetic bioprinting of stem cell-based tissues. Bioprinting 30, e00265 (2023).

49. Wilhelm, C., Cebers, A., Bacri, J.-C. & Gazeau, F. Deformation of intracellular endosomes under a magnetic field. European Biophysics Journal 32, 655–660 (2003).

50. Fayol, D. et al. Use of Magnetic Forces to Promote Stem Cell Aggregation During Differentiation, and Cartilage Tissue Modeling. Advanced Materials 25, 2611–2616 (2013).

51. Yoon, H. H., Bhang, S. H., Shin, J.-Y., Shin, J. & Kim, B.-S. Enhanced Cartilage Formation via Three-Dimensional Cell Engineering of Human Adipose-Derived Stem Cells. Tissue Eng. Part A 18, 1949–1956 (2012).

52. Lee, T.-J. et al. Spinner-flask culture induces redifferentiation of de-differentiated chondrocytes. Biotechnol. Lett. 33, 829–836 (2011).

53. Mukherjee, S., Wilson, W. & Geris, L. From human joints to bioreactor setups: Quantifying mechanical stimuli in cartilage physiology and regeneration. J. Mech. Behav. Biomed. Mater. 180, 107476 (2026).

54. Shen, J. K. et al. Standardized Effect Measures Informing Next-Generation Strategies for Mechanical Stimulation in Cartilage Tissue Engineering. Adv. Healthc. Mater. 15, (2026).

55. Koike, M. et al. Mechanical overloading causes mitochondrial superoxide and SOD2 imbalance in chondrocytes resulting in cartilage degeneration. Sci. Rep. 5, 11722 (2015).

56. Nishimuta, J. F. & Levenston, M. E. Response of cartilage and meniscus tissue explants to in vitro compressive overload. Osteoarthritis Cartilage 20, 422–429 (2012).

57. Nickien, M., Heuijerjans, A., Ito, K. & van Donkelaar, C. C. Comparison between in vitro and in vivo cartilage overloading studies based on a systematic literature review. J. Orthop. Res. 36, 2076–2086 (2018).

58. Van de Walle, A., Kolosnjaj-Tabi, J., Lalatonne, Y. & Wilhelm, C. Ever-Evolving Identity of Magnetic Nanoparticles within Human Cells: The Interplay of Endosomal Confinement, Degradation, Storage, and Neocrystallization. Acc. Chem. Res. 53, 2212–2224 (2020).

59. Van de Walle, A. et al. Magnetic nanoparticles in regenerative medicine: what of their fate and impact in stem cells? Mater. Today Nano 11, 100084 (2020).

60. Toth, G. B. et al. Current and potential imaging applications of ferumoxytol for magnetic resonance imaging. Kidney Int. 92, 47–66 (2017).

61. Mary, G. et al. High-Throughput Differentiation of Embryonic Stem Cells into Cardiomyocytes with a Microfabricated Magnetic Pattern and Cyclic Stimulation. Adv. Funct. Mater. 30, (2020).

62. Salinas, E. Y., Hu, J. C. & Athanasiou, K. A Guide for Using Mechanical Stimulation to Enhance Tissue-Engineered Articular Cartilage Properties. Tissue Eng. Part B Rev. 24, 345–358 (2018).

63. Khatib, N., Parisi, C. & Nowlan, N. Differential effect of frequency and duration of mechanical loading on fetal chick cartilage and bone development. Eur. Cell. Mater. 41, 531–545 (2021).

64. Mukherjee, S., Wilson, W. & Geris, L. From human joints to bioreactor setups: Quantifying mechanical stimuli in cartilage physiology and regeneration. J. Mech. Behav. Biomed. Mater. 180, 107476 (2026).

65. Anderson, D. E. & Johnstone, B. Dynamic Mechanical Compression of Chondrocytes for Tissue Engineering: A Critical Review. Front. Bioeng. Biotechnol. 5, (2017).

66. Natenstedt, J., Kok, A. C., Dankelman, J. & Tuijthof, G. J. What quantitative mechanical loading stimulates *in vitro* cultivation best? J. Exp. Orthop. 2, (2015).

67. Ng, K. W. et al. Duty Cycle of Deformational Loading Influences the Growth of Engineered Articular Cartilage. Cell. Mol. Bioeng. 2, 386–394 (2009).

68. Petitjean, N. et al. Complex deformation of cartilage micropellets following mechanical stimulation promotes chondrocyte gene expression. Stem Cell Res. Ther. 14, 226 (2023).

69. Waldman, S. D., Couto, D. C., Grynpas, M. D., Pilliar, R. M. & Kandel, R. A. A single application of cyclic loading can accelerate matrix deposition and enhance the properties of tissue-engineered cartilage. Osteoarthritis Cartilage 14, 323–330 (2006).

70. Lima, E. G. et al. The beneficial effect of delayed compressive loading on tissue-engineered cartilage constructs cultured with TGF-β3. Osteoarthritis Cartilage 15, 1025–1033 (2007).

71. Ge, Y. et al. Effects of Mechanical Compression on Chondrogenesis of Human Synovium-Derived Mesenchymal Stem Cells in Agarose Hydrogel. Front. Bioeng. Biotechnol. 9, (2021).

72. Donnelly, K. et al. A Novel Bioreactor for Stimulating Skeletal Muscle *In Vitro*. Tissue Eng. Part C Methods 16, 711–718 (2010).

73. Lückgen, J., Raqué, E., Reiner, T., Diederichs, S. & Richter, W. NFκB inhibition to lift the mechano-competence of mesenchymal stromal cell-derived neocartilage toward articular chondrocyte levels. Stem Cell Res. Ther. 13, 168 (2022).

74. Levato, R. et al. From Shape to Function: The Next Step in Bioprinting. Advanced Materials 32, (2020).

75. MacBarb, R. F. et al. Passive strain-induced matrix synthesis and organization in shape-specific, cartilaginous neotissues. Tissue Eng. Part A 20, 3290–302 (2014).

76. Park, I.-S. et al. Effect of joint mimicking loading system on zonal organization into tissue-engineered cartilage. PLoS One 13, e0202834 (2018).

77. Nagel, T. & Kelly, D. J. Mechanically induced structural changes during dynamic compression of engineered cartilaginous constructs can potentially explain increases in bulk mechanical properties. J. R. Soc. Interface 9, 777–789 (2012).

78. Wu, Y. et al. Hybrid Bioprinting of Zonally Stratified Human Articular Cartilage Using Scaffold-Free Tissue Strands as Building Blocks. Adv. Healthc. Mater. 9, e2001657 (2020).

79. Deckers, T., Hall, G. N., Papantoniou, I., Aerts, J.-M. & Bloemen, V. A platform for automated and label-free monitoring of morphological features and kinetics of spheroid fusion. Front. Bioeng. Biotechnol. 10, (2022).

80. Wilhelm, F. G. J.-C. B. C. Magnetophoresis and ferromagnetic resonance of magnetically labeled cells. European Biophysics Journal 31, 118–125 (2002).

81. Fonnum, G., Johansson, C., Molteberg, A., Mørup, S. & Aksnes, E. Characterisation of Dynabeads® by magnetization measurements and Mössbauer spectroscopy. J. Magn. Magn. Mater. 293, 41–47 (2005).

