## Supplementary Information for "Magnetic actuation drives cartilage tissue maturation and assembly"

[1]Department of Orthopedics, University Medical Center Utrecht,
Heidelberglaan 100, 3584 CX, Utrecht
The Netherlands

[2]Regenerative Medicine Center Utrecht,
Uppsalalaan 8, 3584 CT, Utrecht
The Netherlands

[3] Institute of Robotics and Intelligent Systems, ETH,
Zurich,
Switzerland

[4] Department of Clinical Sciences, Faculty of Veterinary Sciences, Utrecht University,
Yalelaan 108, 3584 CM, Utrecht
The Netherlands

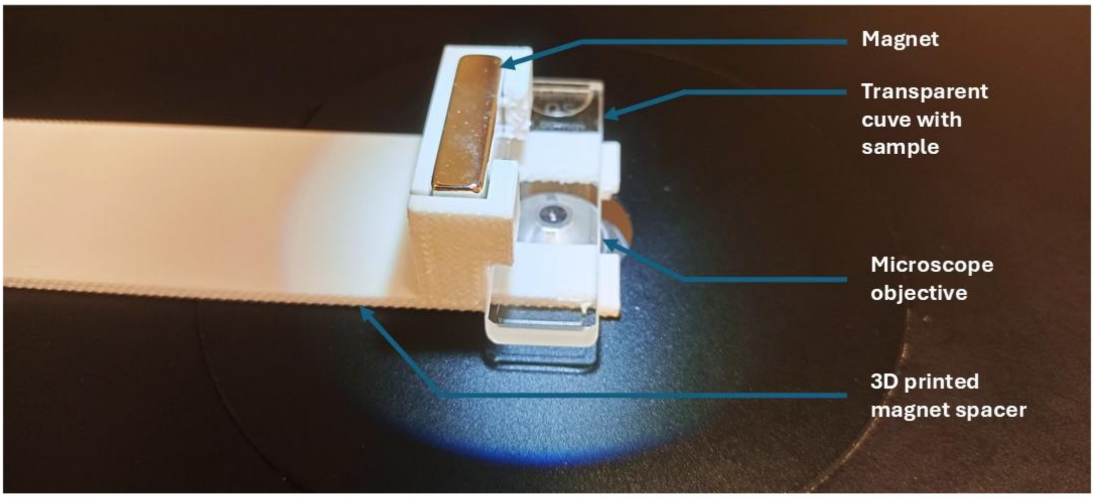


***Supplementary Figure 1. Magnetophoresis system.***

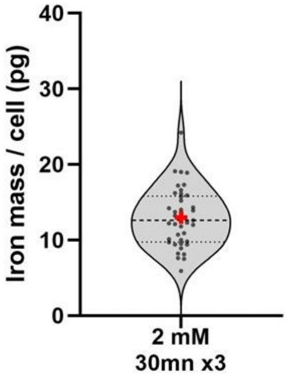


***Supplementary Figure 2. Distribution of internalized iron per adult ACPC following a sequential magnetic labeling***

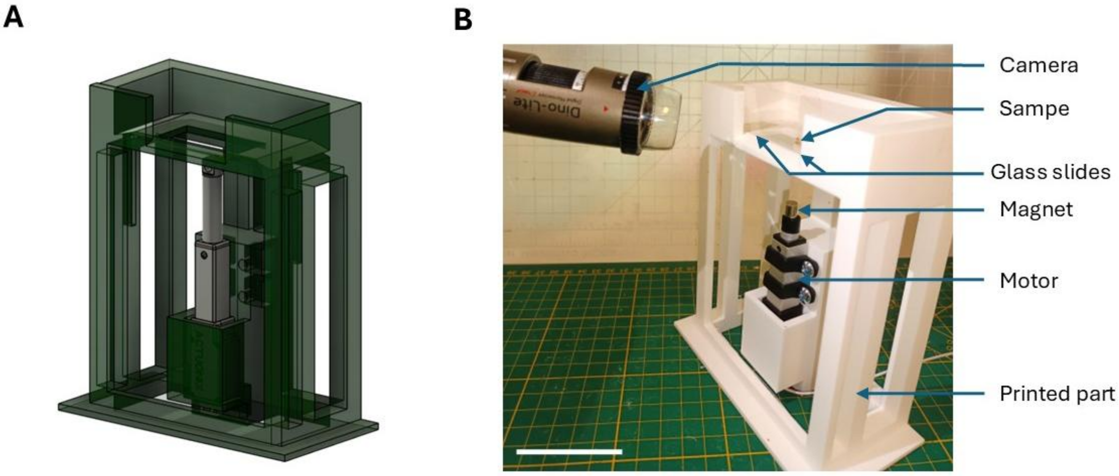


***Supplementary Figure 3. System to visualize magnetic stimulation of spheroids.*** *(A) 3D model and (B) image with indications of the system meant to apply magnetic stimulation on magnetic spheroids while they are being filmed with a Dino camera (scale bar = 5 cm).*

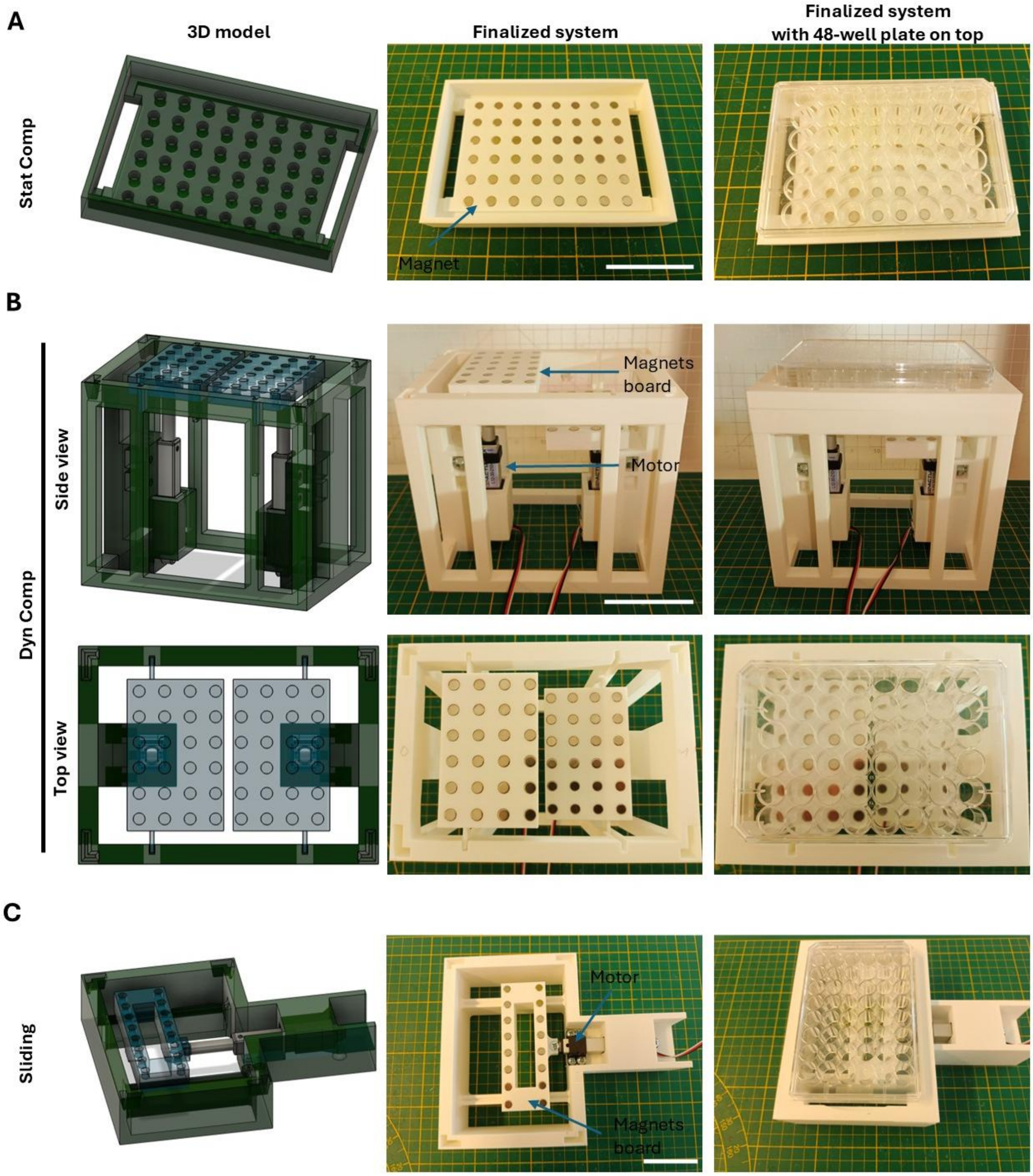


***Supplementary Figure 4. Magnetic bioreactors.*** *3D models and images of the bioreactors with and without a 48-well plate on top, meant to apply (A) static compression, (B) dynamic compression and (C) dynamic sliding (scale bar = 5 cm).*

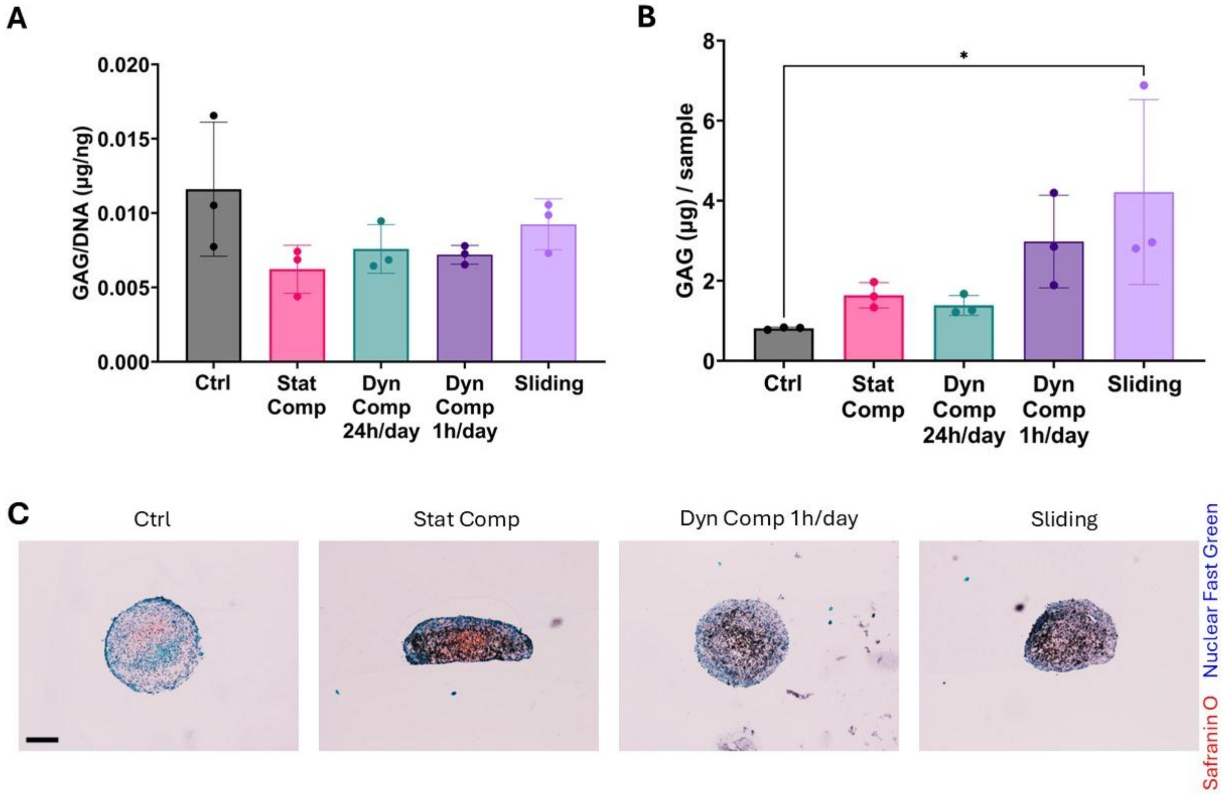


***Supplementary Figure 5. Dynamic magnetic stimulation initiated on day 14 improves chondrogenesis of adult ACPCs spheroids.*** *(A) GAG/DNA content and (B) overall GAG content per sample for 28-day-old adult ACPC spheroids stimulated from day 14 onwards by static magnetic compression, dynamic magnetic compression, either 1h or 24h per day, and dynamic sliding for 1h per day. (C) Safranin O staining, counterstained with Nuclear Fast Green, of 28-day-old spheroids that underwent the different stimulation regimes (scale bar = 200 µm).*

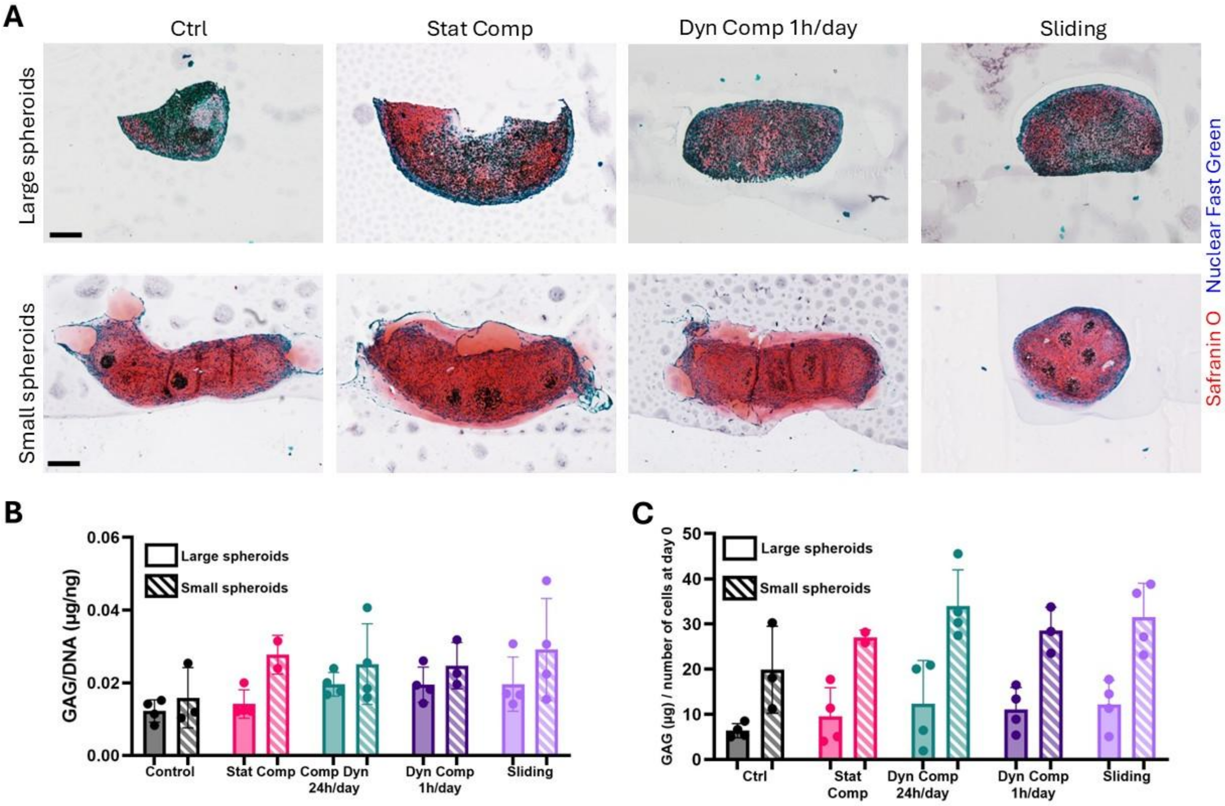


***Supplementary Figure 6. Magnetic assembly of adult ACPC spheroids.*** *(A) Safranin O staining, counterstained with Nuclear Fast Green, of tissue constructs formed from large and small adult ACPC spheroids, assembled on day 14 and cultured until day 28 under sedimentation (control), static magnetic compression, dynamic magnetic compression for 1 h per day, or dynamic sliding for 1 h per day (scale bar = 200 µm). (B) GAG/DNA content and (C) total GAG content normalized to the initial number of cells (in millions) used to form the spheroids, measured at day 28 in constructs assembled from large or small spheroids under the different stimulation regimens.*

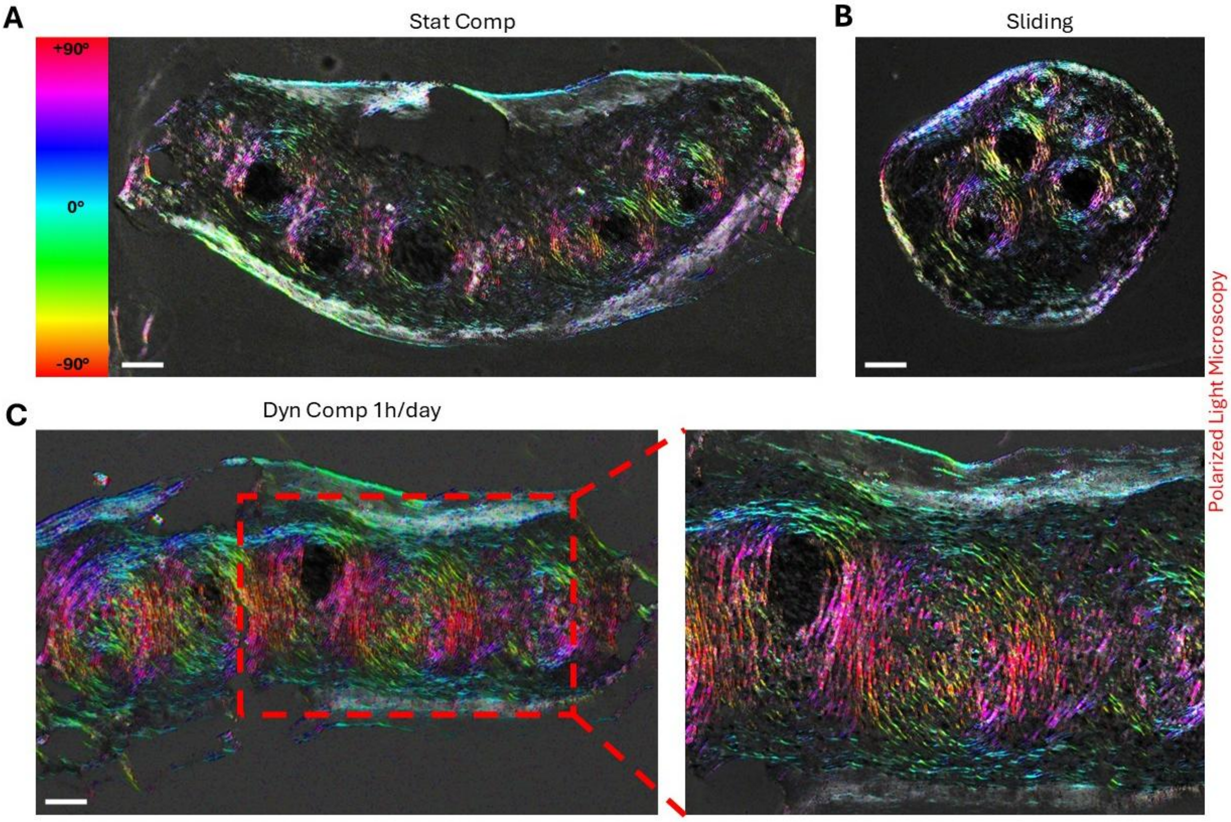


***Supplementary Figure 7. Collagen organization in adult ACPC spheroid assemblies.*** *Collagen orientation maps derived from Picrosirius Red staining imaged under polarized light of 28-day-old tissue assemblies formed from small adult ACPC spheroids, assembled and stimulated from day 14 under (A) static magnetic compression, (B) dynamic sliding for 1 h per day and (C) dynamic magnetic compression for 1 h per day (scale bar = 200 µm).*

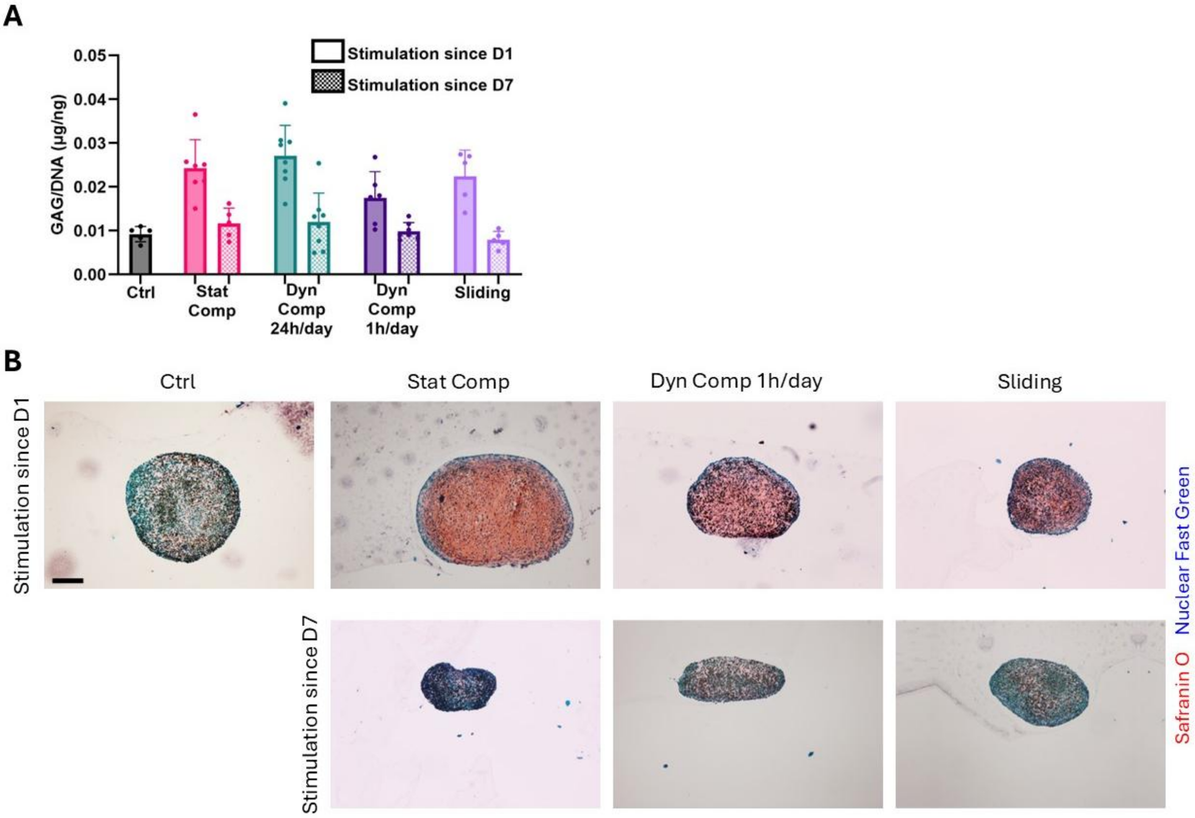


***Supplementary Figure 8. Early stimulation speeds up chondrogenesis in adult ACPC spheroids by day 14.*** *(A) GAG/DNA content at day 14 in adult ACPC spheroids stimulated from day 1 or day 7. (B) Safranin O staining, counterstained with Nuclear Fast Green, of adult ACPC spheroids at day 14, stimulated from day 1 or 7 onwards by static magnetic compression, dynamic magnetic compression, either 1h per day, and dynamic sliding for 1h per day (scale bar = 200 µm).*

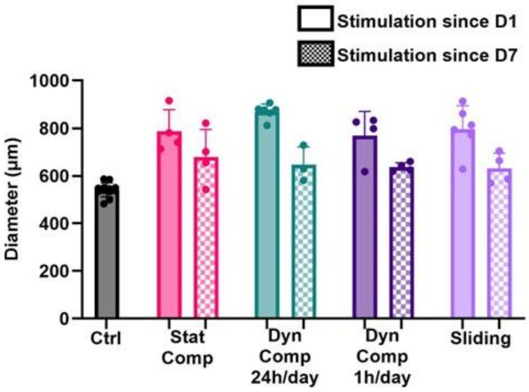


***Supplementary Figure 9. Diameters of foal spheroids on day 14 stimulated from day 1 and 7 onwards.***

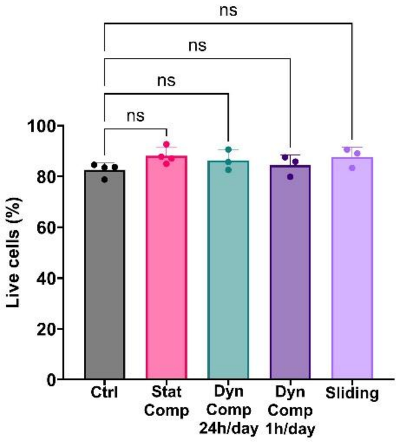


***Supplementary Figure 10. Fractions of live cells in foal ACPC spheroids on day 28 stimulated from day 1 onwards***

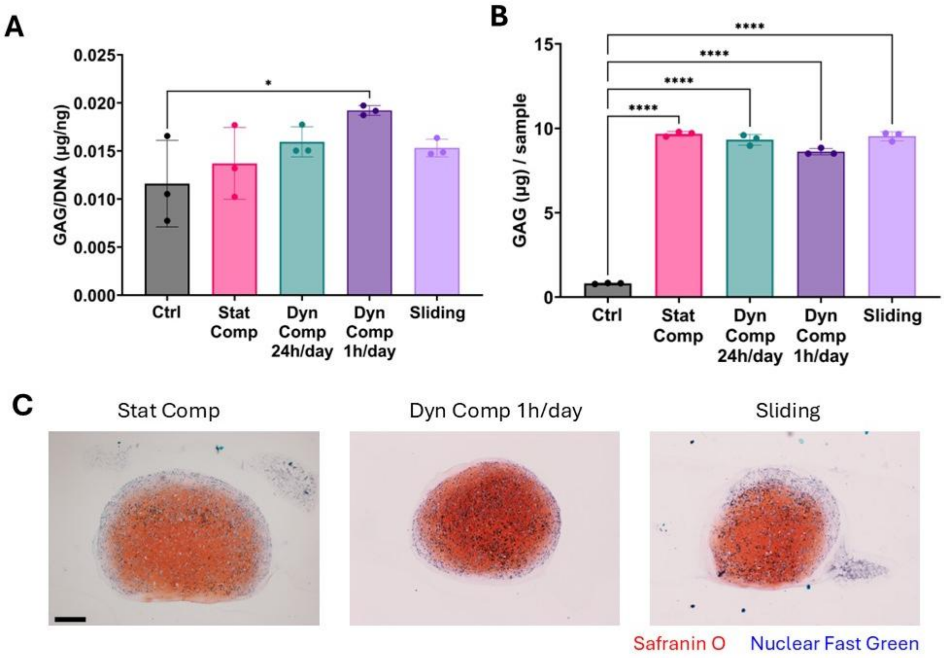


***Supplementary Figure 11. Dynamic magnetic stimulation initiated on day 1 further improves chondrogenesis of adult ACPCs spheroids.*** *(A) GAG/DNA content and (B) overall GAG content per sample for 28-day-old adult ACPC spheroids stimulated from day 1 onwards by static magnetic compression, dynamic magnetic compression, either 1h or 24h per day, and dynamic sliding for 1h per day. (C) Safranin O staining, counterstained with Nuclear Fast Green, of 28-day-old adult ACPC spheroids that underwent the different stimulation regimes (scale bar = 200 µm).*

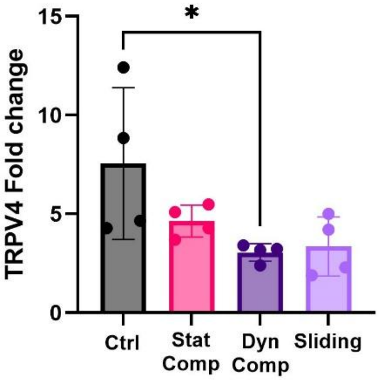



***Supplementary Figure 12. Fold changes in the expression of TRPV4 in foal ACPC spheroids after 1 h of static compression, dynamic compression, or dynamic sliding on day 1, relative to expression levels at day 0.***

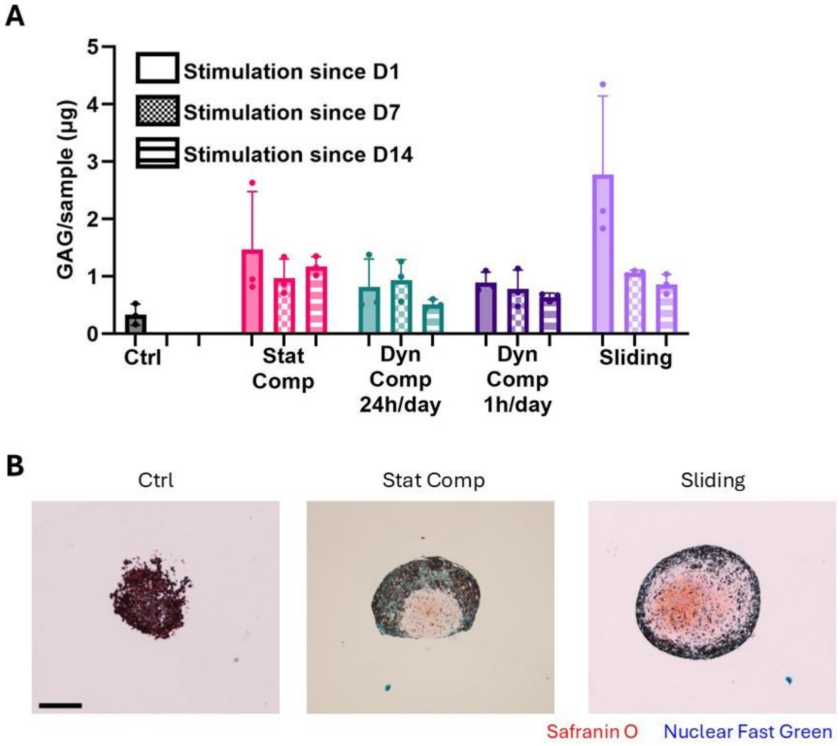



***Supplementary Figure 13. Early stimulation enables GAG production in adult ACPCs spheroids even without TGF-β.*** *(A) Overall GAG content per sample for 28-day-old adult ACPC spheroids stimulated from day 1, 7 and 14 onwards by static magnetic compression, dynamic magnetic compression, either 1h or 24h per day, and dynamic sliding for 1h per day, without the chondrogenic factor TGF-β, otherwise present in differentiation medium. (B) Safranin O staining, counterstained with Nuclear Fast Green, of 28-day-old spheroids that underwent static compression, dynamic sliding and no stimulation, without the chondrogenic factor TGF-β (scale bar = 200 µm).*

| **Gene** | **Forward primer** | **Reverse primer** |
| --- | --- | --- |
| **Col2A1** | GGCAATAGCAGGTTCACGTACA | CGATAACAGTCTTGCCCCACTT |
| **Col1A2** | CGTGACCTCAAGATGTGC | AGAAGACCTTGATGGCGT |
| **YAP** | AACTGCTTCGGCAGGTGAG | CTACGGAGAGCTAATTCCTGAC |
| **TRPV4** | CACTCCGCCATACCCTTACC | TCACCCCAGGGCATTTCTTC |
| **18S** | GTAACCGTTGAACCCCATT | CCATCCAATCGGTAGTAGCG |

***Supplementary Table 1. Forward and reverse primer sequences for RT-qPCR experiments.***

### List and Description of Supplementary Movies:

***Supplementary Movie 1. Movie of the compression of a spheroid, made from the aggregation of magnetically labeled ACPCs 6 fours before filming, in the presence of a magnet approaching below the tissue.***

***Supplementary Movie 2. Movie of the cyclical compression of a 1-day-old magnetically labeled spheroid due to a magnet moving cyclically in the vertical direction below the tissue.***

***Supplementary Movie 3. Movie of the sliding movement of a 14-day-old magnetically labeled spheroid due to the movement of a magnet moving cyclically in the horizontal direction below the culture well, filmed from the top.***

***Supplementary Movie 4. Movie of the sliding movement of a 14-day-old magnetically labeled spheroid due to the movement of a magnet moving cyclically in the horizontal direction below the culture well, filmed from the side.***

***Supplementary Movie 5. Movie of the sliding movement of an assembly of magnetically labeled spheroids at day 14, due to the movement of a magnet moving cyclically in the horizontal direction below the culture well, filmed from the top.***
